# Type I interferon reprograms lymphoid progenitors to drive cDC2 precursor expansion and cDC2 differentiation during inflammation

**DOI:** 10.64898/2026.12.18.775125

**Authors:** Yu-Ling Hsiao, Ivan L. Dzhagalov, Chien-Kuo Lee

## Abstract

Conventional dendritic cells (cDCs) arise from lymphoid and myeloid progenitors, but whether these parallel routes are differentially deployed during inflammation remains unclear. Combining *in vitro* differentiation with *Il7r-*Cre fate mapping, we show that Toll-like receptor 7 (TLR7) stimulation and influenza A virus (IAV) infection redirect lymphoid progenitors from a default plasmacytoid DC (pDC) fate toward cDC differentiation. Transcriptomic profiling reveals that TLR7 activation attenuates pDC priming while inducing a cDC-associated program, a rewiring that requires IFNAR1 or STAT1. *In vivo* IAV infection expands lymphoid-derived type 2 cDC precursors (pre-cDC2s) in the bone marrow, while leaving the myeloid-derived pre-cDC2 pool intact. Single-cell profiling shows that lymphoid- and myeloid-derived pre-cDC2s converge on a shared cDC2 identity yet retain origin-associated transcriptional programs. These findings identify lymphoid progenitors as an inducible source of cDC2s and reveal origin-selective control of DC output during antiviral inflammation.

## Introduction

Dendritic cells (DCs), including pDCs and cDCs, are innate immune sentinels that detect invading pathogens and shape T-cell responses. cDCs comprise two major functionally distinct subsets, type 1 cDC (cDC1) and type 2 cDC (cDC2) (Guilliams et al., 2014; Anderson et al., 2021). DC development is coordinated by extrinsic cytokine signals and intrinsic transcription factor (TF) networks (Belz and Nutt, 2012). Flt3 signaling is required to generate all DC subsets (McKenna et al., 2000; Karsunky et al., 2003; Waskow et al., 2008; Momenilandi et al., 2024). PU.1 promotes DC development, regulates Flt3 expression in a dose-dependent manner, and balances cDC and pDC developmental programs (Nutt and Chopin, 2020; Carotta et al., 2010; Onai et al., 2006; Chopin, 2019). Other TFs, including IRF8, are essential for cDC1 development. By contrast, IRF4 supports cDC2 development and function. Distinct cDC2 populations differentially depend on KLF4 and Notch2, contributing to their functional differences (Tussiwand, 2015; Persson et al., 2013; Satpathy, 2013). TCF4 is essential for pDC development and maintenance (Reizis, 2019; Cisse, 2008; Swiecki and Colonna, 2015). Recent studies have further revealed heterogeneity within the DC compartment, describing populations such as DC3s (Liu, 2023; Dutertre et al., 2019), transitional DCs (Leylek, 2019; Sulczewski et al., 2023), and pDC-like cells (Rodrigues, 2023), highlighting the diversity of DC populations.

DCs are short-lived and continuously replenished from the bone marrow (BM) (Belz and Nutt, 2012). Steady-state cDCs arise primarily from myeloid pathways: common myeloid progenitors (CMPs) give rise to monocyte-DC progenitors (MDPs), which generate CDPs and cDC-committed precursors (pre-cDCs) (Fogg et al., 2006; Onai et al., 2007; Naik et al., 2007). Lineage commitment to cDC1s and cDC2s is already evident in the BM, where pre-cDC1s and pre-cDC2s have been identified (Grajales-Reyes, 2015; Schlitzer, 2015). Compared with myeloid progenitors (MyPs), lymphoid progenitors (LyPs) favor pDC over cDC potential (Chen, 2013; Chen et al., 2015; Wu et al., 2001; Sathe et al., 2013). Within the lymphoid-lineage compartment, pDC potential increases progressively from all-lymphoid progenitors (ALPs), through B-cell-biased lymphoid progenitors (BLPs), to pDC precursors (pre-pDCs) (Inlay, 2009; Rodrigues, 2018; Dress, 2019). Several studies suggest that cDC2s have more diverse origins than cDC1s, arising from myeloid-derived pre-cDC2s and lymphoid intermediates such as pDC-like cells and lymphocyte-primed cDC precursors (Kanayama et al., 2025; Rodrigues, 2024). However, these studies have characterized DC developmental pathways under steady-state conditions and have not directly examined how progenitors differentiate into DCs during inflammation.

Hematopoietic progenitors express TLRs and alter their lineage output in response to microbial components (Buechler et al., 2016; Nagai et al., 2006; Takizawa et al., 2017). Systemic viral infections disrupt DC homeostasis by reprogramming BM progenitor potential, reducing pDC output with a relative increase in cDC2s (Jo et al., 2025; Macal, 2018) and selectively directing CLPs toward DC differentiation at the expense of B cell development (Welner, 2008). In addition to altering progenitor differentiation, local IAV infection induces emergency cDCpoiesis in the BM to replenish cDCs depleted at infected sites (Cabeza-Cabrerizo et al., 2019). This process mobilizes cells from the BM to infected lungs and draining lymph nodes (dLNs) (Pereira Da Costa et al., 2023), thereby supporting local cDC populations and IAV-specific T cell responses (Cabeza-Cabrerizo et al., 2021). Although pre-cDC mobilization during IAV infection is well established, it remains unclear whether infection alters the relative contributions of LyPs and MyPs to individual cDC subsets.

In this study, we combined *in vitro* differentiation, *Il7r*-Cre lineage tracing, genetic loss-of-function models, and transcriptomic profiling to investigate how TLR7-driven inflammation or IAV infection influences lymphoid and myeloid contributions to cDC development. We demonstrate that these inflammatory cues activate an instructive IFN-I-STAT1 axis, directing LyPs toward a cDC2-biased trajectory via an IFN-imprinted pre-cDC2 intermediate, rather than expanding all progenitor pools. Collectively, our findings indicate that LyPs harness their developmental plasticity to promote cDC2 differentiation and expand the cellular origins of cDC2s.

## Results

### TLR7 signaling promotes cDC differentiation from lymphoid progenitors

LyPs, like CLPs, have greater potential to develop into pDCs but limited ability to generate cDCs under steady-state conditions (Rodrigues, 2018; Dress, 2019). However, their role in DC homeostasis and the mechanisms underlying inflammatory states, such as viral infections, remain incompletely understood. CLPs express high levels of TLR7 and TLR9 and can detect viral infections (Takizawa et al., 2012). To explore how TLR7-mediated viral RNA sensing affects DC differentiation from CLPs, we sorted CLPs and cultured them *in vitro* with FL, with or without R848, a TLR7 agonist. FL alone predominantly supported pDC development and, to a lesser extent, cDC development (Fig. 1A–B), consistent with our previous reports (Chen, 2013). However, R848 promoted cDC but impaired pDC generation in a dose-dependent manner. Both cDC1 and cDC2 subsets were increased upon R848 stimulation (Fig. 1A–B).

**Fig. 1.**
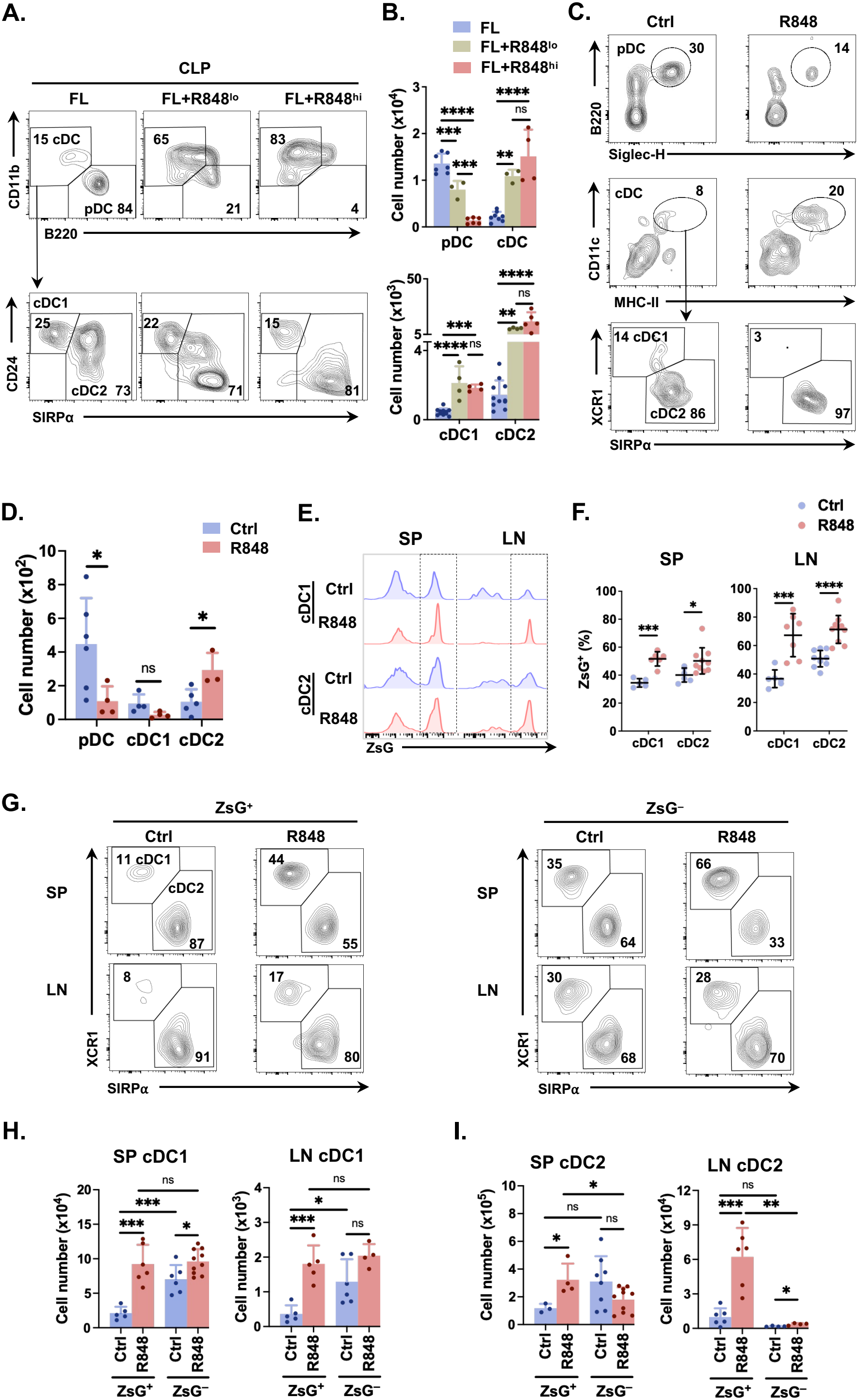
TLR7 signaling redirects DC development by promoting cDC generation from CLPs. (A–B) CLPs were stimulated with FL or FL+R848 (R848^lo^ 15 ng/mL; R848^hi^ 100 ng/mL) for 2 days, then cultured in FL-only medium for an additional 4 days. Representative plots showing CLP-derived pDCs and cDCs (pre-gate: CD11c^int/+^), and cDC subsets (pre-gate: CD11c^int/+^B220^−^CD11b^+^) on day 6 (A). Numbers for each population are shown (B, *n* = 3–12). Each dot represents an individual experiment; bars indicate mean ± SD. Statistical significance was determined by one-way ANOVA. *, *p* < 0.05; **, *p* < 0.01; ***, *p* < 0.001; ****, *p* < 0.0001; ns, not significant. (C–D) CLPs from CD45.2 mice were transferred into sublethally irradiated CD45.1 mice, followed by two consecutive intraperitoneal (i.p.) injections of either DMSO (Ctrl) or R848. Five days post-transfer, the progeny of CD45.2^+^ cells in the spleen (SP) were analyzed for pDCs and cDC subsets. Representative plots showing pDCs and cDCs (pre-gate: CD45.2^+^Lin^−^) and cDC subsets (pre-gate: CD45.2^+^Lin^−^CD11c^+^MHC-II^+^). (C). Cell numbers for each population are shown (D, *n* = 3–6). Each dot represents one mouse; bars indicate mean ± SD. Statistical significance was determined by two-tailed unpaired Student’s *t*-tests. (E–I) *Il7r^cre^R26^ZsG^* reporter mice were subjected to two consecutive i.p. injections of either DMSO (Ctrl) or R848. Five days later, spleen (SP) and lymph nodes (LN) were harvested and analyzed by flow cytometry. Representative plots showing the ZsG labeling in cDC1s and cDC2s (E). The labeling frequency of ZsG^+^ in the indicated subsets (F, *n* = 5–10). Each dot represents one mouse; bars indicate mean ± SD. Statistical significance was determined by two-tailed unpaired Student’s *t*-tests. *, *p* < 0.05; **, *p* < 0.01; ***, *p* < 0.001. Representative plots showing cDC1s and cDC2s in ZsG^+^ and ZsG^−^ compartments from the SP and LN (pre-gate: Lin^−^CD11c^+^MHC-II^+^) (G). Numbers of ZsG^+^ and ZsG^−^ cDC1s (H) and cDC2s (I) from the SP and LN are shown (*n* = 3–10). Each dot represents one mouse; bars indicate mean ± SD. Statistical significance was determined by two-tailed unpaired Student’s *t*-tests. *, *p* < 0.05; **, *p* < 0.01; ***, *p* < 0.001; ns, not significant.

CLPs also preferentially express TLR2 and TLR4 (Nagai et al., 2006). Pam_3_CSK_4_ and LPS likewise promoted cDC while suppressing pDC development, but unlike R848, they attenuated cDC1 and enhanced cDC2 output from CLPs (Fig. S1A–B). MyPs behaved differently. R848 reduced pDC generation from CMPs and CDPs without increasing cDC output, and reduced cDC1 generation from CDPs but not CMPs (Fig. S1C–F). TLR signals therefore reshape DC development from LyPs, and, to a lesser extent, from MyPs, and the cDC subset produced depends on which TLR is engaged.

We next investigated whether DC differentiation from CLPs is redirected *in vivo*, using adoptive cell transfer (ACT) and fate-mapping approaches. For ACT, CLPs from CD45.2^+^ donor mice were transferred into sub-lethally irradiated CD45.1^+^ recipients and stimulated with either DMSO (control) or R848. R848 reduced donor-derived splenic pDCs and increased cDC2s, with no significant change in cDC2s (Fig. 1C–D), in contrast to an increase in cDC1s *in vitro* (Fig. 1A–B). TLR7 signaling therefore redirects CLP developmental output in vivo, although cDC1 generation may depend on the tissue environment.

Irradiation in transfer assays perturbs the BM niche, so we turned to *Il7r^cre^R26^ZsGreen^* (*R26^ZsG^)* fate-mapping mice, which trace cDC but not pDC development from LyPs, as pDCs constitutively express *Il7r*^33^. In control mice, splenic and lymph node (LN) cDC1s and cDC2s showed basal ZsGreen (ZsG) labeling (Fig. 1E–F). ZsG^−^, predominantly myeloid-derived cDC1s outnumbered ZsG^+^ lymphoid-derived cDC1s (Fig. 1G–H), suggesting that the myeloid lineage is the major source of steady-state cDC1s. By contrast, splenic ZsG^+^ and ZsG^−^ cDC2 numbers were comparable, and ZsG^−^ cDC2s were even fewer than ZsG^+^ cDC2s in the LN under steady-state conditions (Fig. 1G and I). R848 markedly increased the labeling frequency and number of ZsG^+^ cDC1s and cDC2s, whereas the increase in the ZsG^−^ compartment was limited to cDC1s in the spleen and cDC2s in the LN. R848-induced increases in ZsG^+^ cDC subsets matched or exceeded those in their ZsG^−^ counterparts (Fig. 1E–I), suggesting that LyPs contribute to the cDC pool at least as much as MyPs during inflammation.

Collectively, these data show that TLR7 signaling redirects CLP commitment from pDCs toward cDC differentiation, converting pDC-biased into cDC-biased progenitors.

### TLR7 signaling reprograms CLPs from a pDC- to a cDC-associated transcriptional state

Because CLPs received R848 only during the first two days of in vitro culture, we hypothesized that inflammation reprograms DC fate early in differentiation. To determine how TLR7 signaling shapes DC differentiation programs, we performed bulk RNA sequencing (RNA-seq) on CLPs treated with FL or FL+R848 for 6 h and 48 h, using freshly isolated CLPs as controls. Compared with FL alone, FL+R848 altered gene expression at both time points (Fig. 2A and S2A). Gene Ontology (GO) analysis revealed that the upregulated differentially expressed genes (DEGs) were enriched for pathways associated with antiviral immune responses (Fig. 2B and S2B), suggesting that TLR7 signaling activates and sustains an IFN-mediated antiviral transcriptional program in CLPs. Ingenuity Pathway Analysis (IPA) of downregulated DEGs predicted decreased activity of processes, including “Differentiation of pDCs” and “Systemic autoimmune syndrome” (Fig. 2C), indicating that TLR7 signaling suppresses transcriptional programs that govern pDC differentiation and their established role in systemic autoimmunity (Huang et al., 2015).

**Fig. 2.**
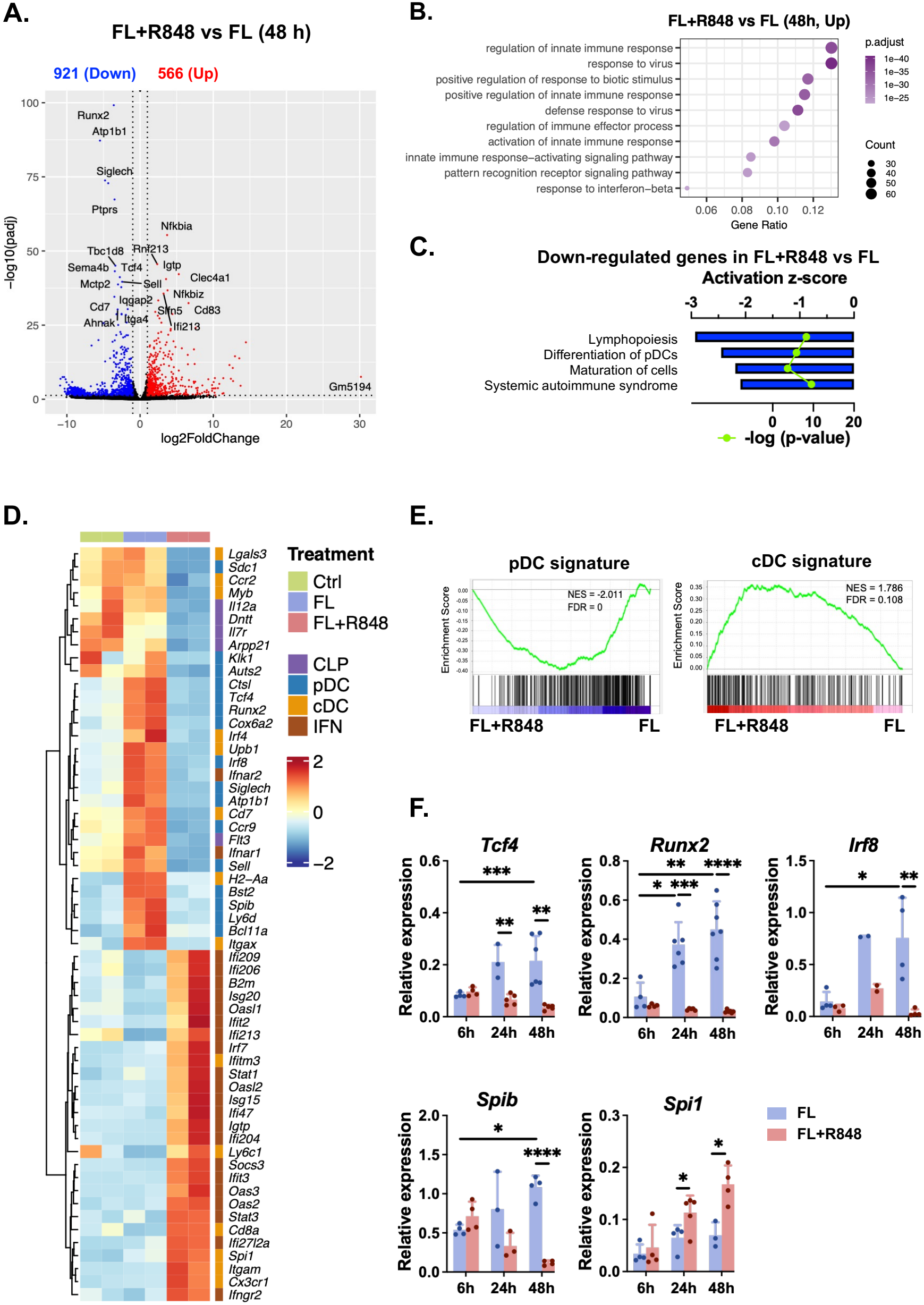
TLR7 signaling enhances cDC-specific gene expression at the expense of pDC-specific gene expression. (A–E) CLPs were freshly sorted (Ctrl) or stimulated with FL or FL+R848 for 48 h, then subjected to bulk RNA-seq. Volcano plot comparing FL and FL+R848 after 48 h. Genes with adjusted *P* < 0.05 and fold change ≥ 2 or ≤ −2 are shown in red (upregulated) and blue (downregulated); genes with adjusted *P* < 10^-6^ are labeled (A). Gene Ontology (GO) enrichment analysis of upregulated DEGs in CLPs treated with FL+R848 versus FL for 48 h. The top 10 GO terms, ranked by adjusted p-value, are shown in (B). Ingenuity Pathway Analysis (IPA) of downregulated genes in FL+R848 versus FL, showing predicted diseases and biological functions. Green dots indicate significance (−log p-value); blue bars indicate negative activation z-scores, predicting a decreased activation state (C). Heatmap of z-score-normalized expression in CLPs treated with FL, FL+R848, or without treatment (Ctrl) for 48 h; genes were ordered by hierarchical clustering. Genes related to CLP identity (purple), pDC differentiation (blue), cDC differentiation (orange), and interferon (IFN) signaling (brown) are highlighted (D, *n* = 2). Gene set enrichment analysis (GSEA) of pDC and cDC signature gene sets (GSE130966). Normalized enrichment score (NES) and false discovery rate (FDR) are indicated (E, *n* = 2). (F) Expression of selected pDC- or cDC-associated transcription factors in CLPs treated with FL or FL+R848 at the indicated time points was measured by RT-qPCR. Relative expression was normalized to *Rpl7* (*n* = 2–7). Each dot represents an individual experiment; bars indicate mean ± SD. Comparisons between FL and FL+R848 at each time point were made by two-tailed unpaired Student’s *t*-tests, and comparisons across time points within each treatment were made by one-way ANOVA. Comparisons involving groups with *n* = 2 are shown without statistical testing.*, *p* < 0.05; **, *p* < 0.01; ***, *p* < 0.001; ****, *p* < 0.0001; ns, not significant.

Hierarchical clustering of DEGs separated CLP-, pDC-, cDC-, and IFN-associated programs (Fig. 2D). CLP transcripts, *Il12a*, *Dntt*, *Il7r*, and *Arpp21* remained high in Ctrl and FL, but low in FL+R848. FL induced expression of pDC TFs, *Tcf4*, *Runx2*, *Irf8*, *Spib*, and *Bcl11a* (Cisse, 2008; Zhang et al., 2023; Chopin, 2016; Sawai, 2013), and surface markers, *Siglech*, *Ccr9*, and *Ly6d*, while R848 suppressed them. Instead, it induced canonical ISGs and cDC-associated genes. GSEA also showed that the pDC signature was enriched in FL. In contrast, the cDC signature was enriched in FL+R848 (Fig. 2E). These results suggest that Flt3 and TLR7 signaling drive opposing transcriptional programs in CLPs during early differentiation.

We next performed RT-qPCR to confirm TLR7 signaling effects and characterize the kinetics of transcriptional reprogramming in CLPs. At 6 h, FL and FL+R848 showed no differences. By 24 h, FL progressively increased expression of pDC TFs, including *Tcf4*, *Runx2*, *Irf8*, and *Spib*, whereas R848 markedly blocked this induction (Fig. 2F), consistent with impaired pDC output *in vitro* (Fig. 1A–B). Notably, the inhibitory effect was evident at 24 h and persisted through 48 h. In contrast, R848 increased expression of the cDC-promoting TF *Spi1*, starting at 24 h, and it was significantly elevated at 48 h compared with FL alone (Fig. 2F). Together, these findings suggest that the transcriptional changes align with the pDC and cDC potential of CLPs, and that TLR7 signaling imposes this lineage determination early during differentiation.

### TLR7 signaling-induced IFN-I facilitates reprogramming of cDC differentiation from CLPs

To identify the signal linking TLR7 engagement to changes in DC output, we analyzed upstream regulators of the genes upregulated by R848. This analysis predicted activation of IRF3, IRF7, and STAT1, components of the IFN-I pathway (Fig. 3A). We therefore asked whether the change in DC output requires a trans-acting factor and, if so, whether that factor is IFN-I. We therefore cocultured WT CD45.1 CLPs and MyD88-deficient (*Tie2^cre^Myd88*^f/f^) CD45.2 CLPs, which cannot signal through TLR7 and retained pDC potential when cultured alone (Fig. S3A–B). During co-culture, these cells partially recapitulated the R848 response, losing pDCs and gaining cDCs (Fig. S3C–D), indicating that a factor released by TLR7-responsive CLPs acts in trans to enhance cDC output. IFN-I is a strong candidate for this factor, as pan-*Ifna* transcripts rose within 1 h of stimulation, together with IFN-stimulated gene (ISG) expression (Fig. 3B), and IFN-α and IFN-β proteins accumulated in culture supernatants (Fig. 3C), confirming that CLPs mount an IFN-I response to TLR7 stimulation. To further investigate the requirement of IFN-I signaling, we used CLPs lacking IFNAR1 or its downstream mediator STAT1. Under steady-state conditions (FL alone), both genotypes generated fewer pDCs than WT CLPs (Fig. 3D–E), consistent with an essential role of IFN-I in pDC development from CLPs(Chen, 2013). After R848 stimulation, the shift in DC output was abolished in both *Ifnar1^−/−^* and *Stat1^−/−^* CLPs (Fig. 3D–E). Together, these findings suggest that IFN-I/STAT1 signaling shapes DC output from CLPs and support a model in which a TLR7–IFN-I axis mediates DC developmental programs during inflammation.

**Fig. 3.**
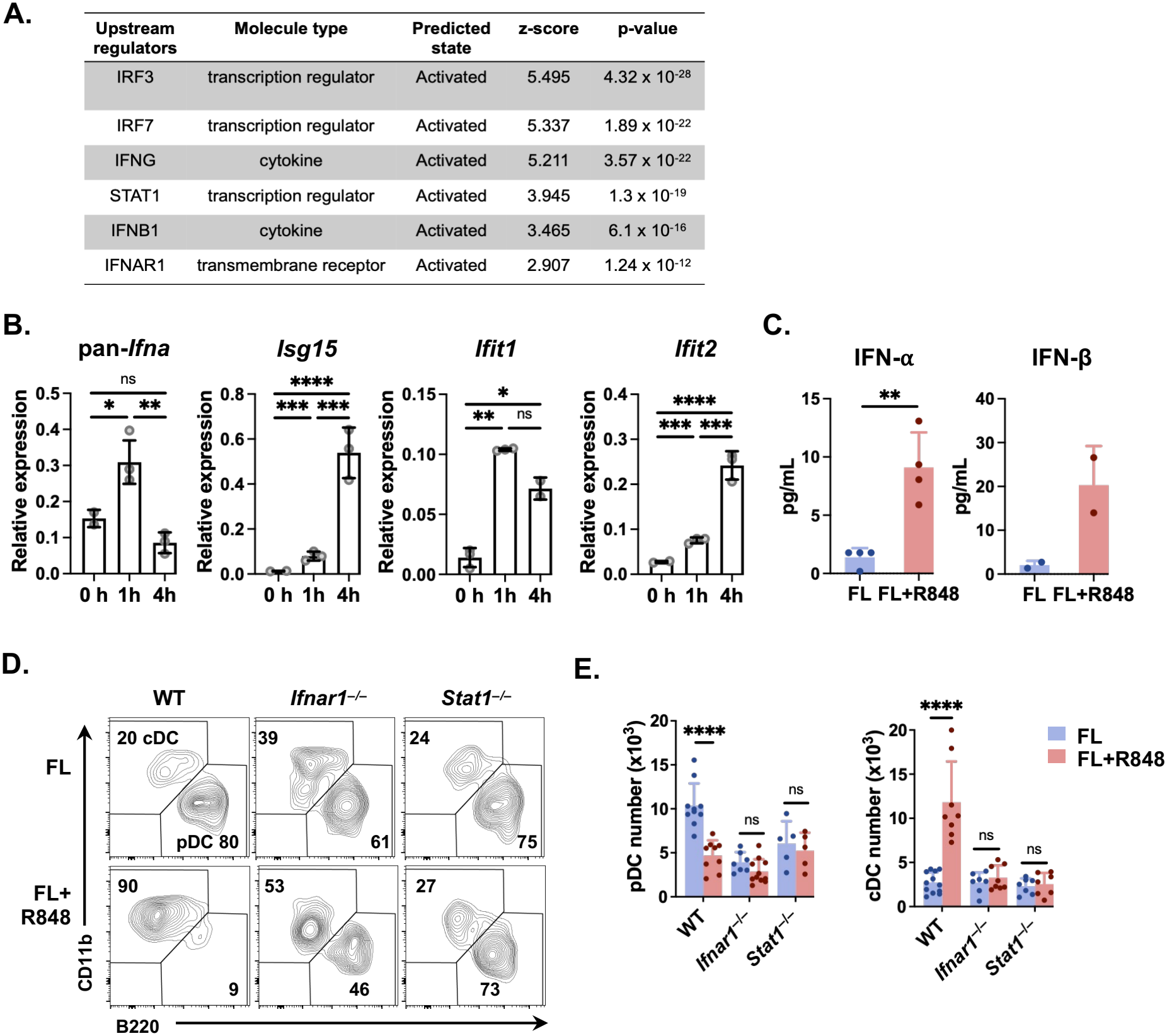
TLR7 signaling-induced IFN-I facilitates reprogramming of cDC differentiation from CLPs. (A) IPA was used to predict upstream regulators (z-score > 2) of upregulated DEGs in CLPs treated with FL+R848 or FL for 48 h, using RNA-seq data. (B) CLPs were stimulated with R848 for the indicated times, and expression of pan-*Ifna* and ISGs, including *Isg15*, *Ifit1*, and *Ifit2*, was measured by RT-qPCR. Relative expression was normalized to *Rpl7* (*n* = 2–4). Each symbol represents an individual experiment; bars indicate mean ± SD. Statistical significance was determined by one-way ANOVA. *, *p* < 0.05; **, *p* < 0.01; ***, *p* < 0.001; ****, *p* < 0.0001; ns, not significant. (C) CLPs were treated with R848 for 48 h. IFN-α and IFN-β in culture supernatants were measured by LEGENDplex. (IFN-α, *n* = 4; IFN-β, *n* = 2). Each symbol represents an individual experiment; bars indicate mean ± SD. Statistical significance was determined by two-tailed unpaired Student’s *t*-tests. Comparisons involving groups with *n* = 2 are shown without statistical testing. **, *p* < 0.01. (D–E) CLPs from WT, *Ifnar1*^−/−^ and *Stat1*^−/−^ mice were stimulated with FL or FL+R848 for 2 days, then cultured in FL-only medium for an additional 4 days. Representative plots showing CLP-derived pDCs and cDCs (pre-gate: CD11c^int/+^) on day 6 (D). Numbers for each population are shown (E, *n* = 5–12). Each symbol represents an individual experiment; bars indicate mean ± SD. Statistical significance was determined by two-tailed unpaired Student’s *t*-tests. ****, *p* < 0.0001; ns, not significant.

### TLR7 signaling redirects lymphoid progenitors from pre-pDC to pre-cDC development

To identify the earliest stage at which CLPs and cDC precursors diverge, we performed gene set enrichment analysis (GSEA). Relative to FL alone, FL+R848 reduced enrichment of pre-pDC signatures but increased pre-cDC signatures (Fig. 4A), suggesting that TLR7 signaling shifts the transcriptional profile toward pre-cDCs at the expense of pre-pDCs. To test whether this transcriptional reprogramming translates into changes in precursor abundance, we tracked the intermediate progenitor subsets within the LyP compartments over time. Before stimulation, LyP subsets, including ALPs, BLPs, and pre-pDCs, were present at comparable proportions (Fig. S4A), as reported previously (Rodrigues, 2018). FL gradually increased pre-pDC frequency over time (Fig. 4B–C), consistent with the developmental trajectory from ALPs to pre-pDCs (Rodrigues, 2018). However, R848 increased BLP and ALP numbers at day 2 and day 3, respectively, while suppressing pre-pDC generation (Fig. 4B–C). These results suggest that TLR7 signaling inhibits default pDC commitment downstream of CLPs while preserving the uncommitted LyP pool.

**Fig. 4.**
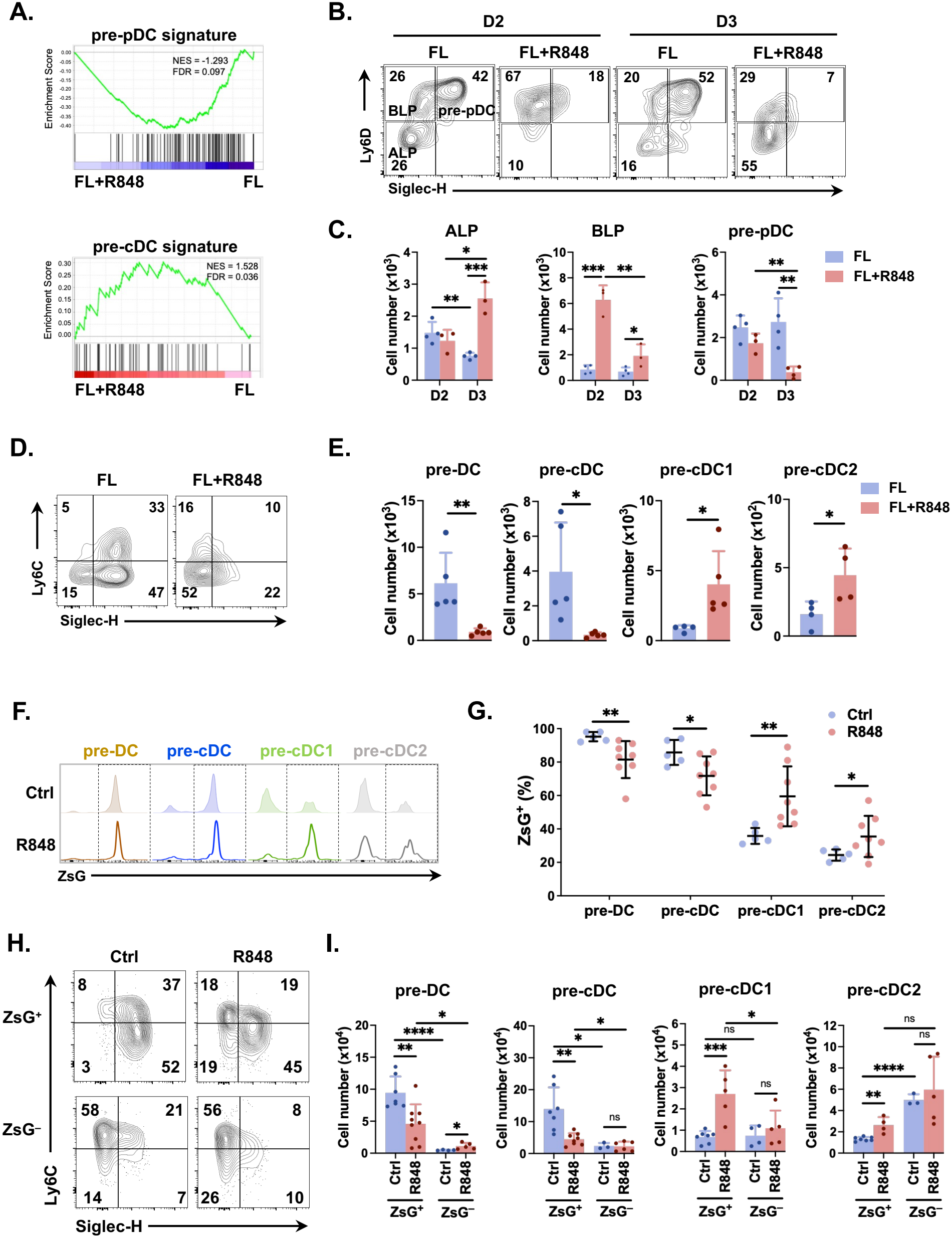
TLR7 signaling redirects lymphoid progenitors from pre-pDC to pre-cDC development. (A) Gene set enrichment analysis (GSEA) of pre-pDC and pre-cDC gene sets (GSE121446) in CLPs treated with FL or FL+R848 for 48 h. Normalized enrichment score (NES) and false discovery rate (FDR) are indicated. (B–C) Purified CLPs were treated with FL or FL+R848 for 2 days (D2), washed, and cultured for an additional day (D3) with FL alone. Representative plots showing ALPs (Siglec-H^−^Ly6D^−^), BLPs (Siglec-H^−^Ly6D^+^), and pre-pDCs (Siglec-H^+^Ly6D^+^) (pre-gate: Lin^−^CD127^+^CD115^−^CD117^int/lo^) (B). Numbers for each population are shown (C, *n* = 3–4). Each symbol represents an individual experiment; bars indicate mean ± SD. Statistical significance was determined by two-tailed unpaired Student’s *t*-tests. *, *p* < 0.05; **, *p* < 0.01; ***, *p* < 0.001. (D–E) Same as in (B), except for analyses of CLP-derived pre-DCs (Siglec-H^+^Ly6C^−^), pre-cDCs (Siglec-H^+^Ly6C^+^), pre-cDC1s (Siglec-H^−^Ly6C^−^), and pre-cDC2s (Siglec-H^−^Ly6C^+^) (pre-gate: Lin^−^ CD11c^+^MHC-II^−^SIRPα^−^) (D). Numbers of each precursor are shown (E, *n* = 4–5). Each symbol represents an individual experiment; bars indicate mean ± SD. Statistical significance was determined by two-tailed unpaired Student’s *t*-tests. *, *p* < 0.05; **, *p* < 0.01. (F–I) *Il7r^cre^R26^ZsG^* mice were subjected to two consecutive i.p. injections of either DMSO (Ctrl) or R848. Two days later, BM cells were harvested and analyzed by flow cytometry. Representative plots showing the ZsG labeling in each DC precursor (F). The labeling frequency of ZsG^+^ in the indicated DC precursors is shown (G, *n* = 5–8). Representative plots showing BM pre-DCs (Siglec-H^+^Ly6C^−^), pre-cDCs (Siglec-H^+^Ly6C^+^), pre-cDC1s (Siglec-H^−^Ly6C^−^), and pre-cDC2s (Siglec-H^−^ Ly6C^+^) (pre-gate: Lin^−^CD11c^+^MHC-II^−^CD135^+^SIRPα^−^) in ZsG^+^ and ZsG^−^ compartments (H). Numbers of ZsG^+^and ZsG^−^ BM DC precursors are shown (I, *n* = 3–9). Each symbol represents one mouse; bars indicate mean ± SD. Statistical significance was determined by two-tailed unpaired Student’s *t*-tests (G–I). *, *p* < 0.05; **, *p* < 0.01; ***, *p* < 0.001; ****, *p* < 0.0001; ns, not significant.

Because the developmental potential of intermediate precursors within CLPs is inherently heterogeneous, the altered cDC output could result from either expansion of a pre-existing cDC-biased subset or an instructive shift in lineage choice within individual progenitors. To distinguish these possibilities, we isolated ALPs, BLPs, and pre-pDCs and differentiated them into DCs *in vitro*. R848 consistently favored cDC over pDC differentiation in all three subsets (Fig. S4B–C), arguing against selective expansion of a single cDC-biased subset. Notably, ALPs and pre-pDCs preferentially gave rise to cDC1s and cDC2s, whereas BLPs mainly produced cDC2s. TLR7 stimulation therefore acts at two levels: it alters the progression of intermediate precursors within CLPs and the DC output of each stage, with both effects enhancing cDC generation.

cDC specification normally proceeds through pre-DC intermediates (Schlitzer, 2015); we next asked whether cDC differentiation from CLPs follows the same route. With FL alone, CLPs mainly produced pre-DCs and pre-cDCs, with few pre-cDC1s and pre-cDC2s (Fig. 4D–E), aligning with their limited cDC output. R848 significantly increased pre-cDC1 and pre-cDC2 numbers while reducing pre-DC and pre-cDC numbers, suggesting that TLR7 signaling enhances the cDC potential in CLPs by driving progression into the pre-cDC1 and pre-cDC2 stages. We next confirmed this *in vivo* using *Il7r*^cre^*R26*^ZsG^ mice. In DMSO-treated controls, nearly all pre-DCs and pre-cDCs were ZsG^+^, whereas pre-cDC1s and pre-cDC2s were largely ZsG^−^ (Fig. 4F–G), mirroring CLP cultures with FL alone and a prior report (Rodrigues, 2024). R848 treatment decreased the ZsG^+^ frequency among pre-DCs and pre-cDCs but increased it by nearly half among pre-cDC1s and pre-cDC2s (Fig. 4F– G). ZsG^+^ pre-DC and pre-cDC numbers likewise declined, whereas ZsG^+^ pre-cDC1s outnumbered their ZsG^−^ counterparts and ZsG^+^ pre-cDC2s reached numbers comparable to those of ZsG^−^ cells (Fig. 4H–I), indicating that LyPs contribute more to the pre-cDC1 and pre-cDC2 pools during inflammation than at steady state. Together, these results show that TLR7 signaling diverts pDC-biased lymphoid progenitors into the cDC lineage, and this diversion is already established at the committed pre-cDC stage both *in vitro* and *in vivo*.

### Influenza infection redirects cDC development from lymphoid progenitors

Although R848 stimulation effectively altered DC development from CLPs, it is a synthetic TLR7 agonist. We therefore asked whether viruses, which carry additional pathogen-associated molecular patterns (PAMPs) and engage broader innate-sensing pathways, elicit a similar phenotype. Direct exposure of CLPs to either IAV (PR8) or vesicular stomatitis virus (VSV), two ssRNA viruses, markedly reduced pDC while increasing cDC generation, favoring cDC2s over cDC1s (Fig. 5A–B and S5A–B), recapitulating the effect of R848 (Fig. 1A–B), as previously described for LCMV infection (Jo et al., 2025; Macal, 2018). Thus, CLPs also rewire their DC differentiation in response to ssRNA viruses. To ask whether this shift occurs in vivo, we infected *Il7r*^cre^*R26*^ZsG^ mice intranasally with PR8 and analyzed them at 7 dpi, when weight loss and lung inflammation peak (Schmit, 2022). Infection was productive, with weight loss and hyperplasia of the mediastinal draining lymph node (dLN) (Fig. S5C–D) (Eriksson et al., 2022). cDC1 and cDC2 numbers increased in both ZsG^+^ and ZsG^−^ compartments in the dLN but were unchanged in the lung (Fig. S5E–H), indicating that cDCs preferentially accumulate in the dLN after infection. In contrast, pDC numbers remained unaltered in the dLN, lung, and BM (Fig. S5I–J). Thus, PR8 infection selectively increases cDCs in the dLN without affecting pDCs, raising the question of how the BM supplies this expanded cDC pool.

**Fig. 5.**
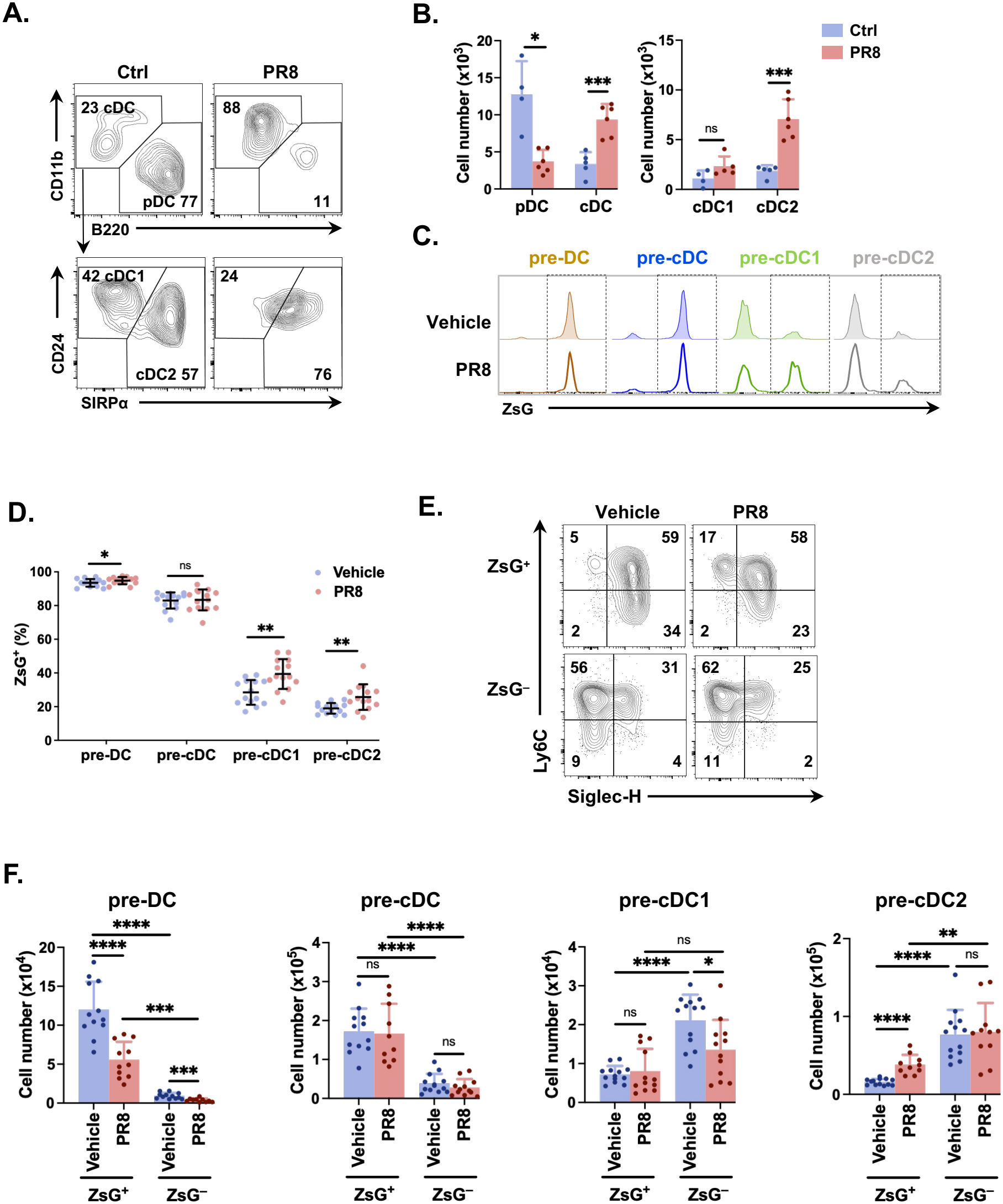
Influenza infection redirects cDC development from lymphoid progenitors. (A–B) CLPs were infected with PR8 at an MOI of 4 for 2 days, then cultured in FL-only medium for an additional 4 days. Representative plots showing CLP-derived pDCs and cDCs (pre-gate: CD11c^int/+^), and cDC subsets (pre-gate: CD11c^int/+^B220^−^CD11b^+^) on day 6 (A). Numbers for each population are shown (B, *n* = 4–6). Each dot represents an individual experiment; bars indicate mean ± SD. Statistical significance was determined by two-tailed unpaired Student’s *t*-tests. *, *p* < 0.05; ***, *p* < 0.001; ns, not significant. (C–F) *Il7r*^cre^*R26*^ZsG^ mice were i.n. infected with PR8 or left uninfected (vehicle). BM DC precursors were analyzed at 7 days post-infection (dpi). Representative plots showing the ZsG labeling in each BM DC precursor (C). The labeling frequency of ZsG^+^ in the indicated BM DC precursors is shown (D, n = 14). Each symbol represents one mouse; bars indicate mean ± SD. Statistical significance was determined by two-tailed unpaired Student’s *t*-tests. *, *p* < 0.05; **, *p* < 0.01; ns, not significant. Representative plots showing BM pre-DCs (Siglec-H^+^Ly6C^−^), pre-cDCs (Siglec-H^+^Ly6C^+^), pre-cDC1s (Siglec-H^−^Ly6C^−^), and pre-cDC2s (Siglec-H^−^Ly6C^+^) (pre-gate: Lin^−^CD11c^+^MHC-II^−^ CD135^+^SIRPα^−^) in ZsG^+^ and ZsG^−^ compartments (E). Numbers of ZsG^+^ and ZsG^−^ BM DC precursors are shown (F, *n* = 10–13). Each symbol represents one mouse; bars indicate mean ± SD. Statistical significance was determined by two-tailed unpaired Student’s *t*-tests. *, *p* < 0.05; **, *p* < 0.01; ***, *p* < 0.001; ****, *p* < 0.0001; ns, not significant.

Because infection-induced cDC accumulation in the periphery depends on recruiting blood-borne pre-DCs rather than proliferating local precursors (Cabeza-Cabrerizo et al., 2021, 2019), the BM could meet this demand either by expanding progenitor pools or by redirecting progenitor fate. To distinguish these, we first examined the early LyP compartment. PR8 infection left it intact, with ALP, BLP, and pre-pDC numbers unchanged (Fig. S5K–L), and preserved pDC numbers in all tissues (Fig. S5G–H). However, the ZsG^+^ frequency increased among pre-DCs, pre-cDC1s, and pre-cDC2s, though not in pre-cDCs (Fig. 5C–D), and this shift was evident at 7 dpi (Fig. S5M). Both ZsG^+^ and ZsG^−^ pre-DC numbers declined after infection, and pre-cDC1 numbers decreased in ZsG^−^ but not the ZsG^+^ fraction, whereas pre-cDC2 numbers increased in ZsG^+^ but not the ZsG^−^ fraction (Fig. 5E–F). The rise in ZsG^+^ frequency therefore has distinct origins across subsets: loss of myeloid-derived cells for pre-cDC1s, and a gain in lymphoid-derived cells for pre-cDC2s. Thus, although lymphoid cells contribute little to the pre-cDC2 pool at homeostasis, influenza infection selectively boosts their contribution without perturbing their myeloid counterparts.

### Influenza infection biases lymphoid progenitors toward the cDC2 lineage and increases the output of pre-cDC2s

To resolve continuous transcriptional dynamics underlying this redirection, we performed single-cell RNA sequencing (scRNA-seq) on BM progenitors spanning the lymphoid (ZsG^+^) and myeloid (ZsG^−^) compartments from vehicle-treated and PR8-infected *Il7r*^cre^*R26*^ZsG^ mice at 7 dpi (Fig. 6A). Notably, the four sorted populations were pooled in equal proportions for library preparation. These datasets report the transcriptional state rather than relative abundance. Clustering resolved 13 clusters covering early progenitors (c1, HSC/LyP; c4, MDP; c2, proliferating), the pDC (c0, c3, c5), cDC1 (c11, c10), cDC2 (c8, c7), and DC3 (c9, c6) lineages, and pro-B/pre-B cells (c12), each defined by marker genes and ordering within each branch by hierarchical clustering (Fig. 6B–D, S6A–B, and Supplementary Table 3). Without infection, ZsG^+^ cells were enriched in pDC- and pro-B/pre-B clusters, and ZsG^−^ cells in MDP and pro-DC3 clusters (Fig. 6E, S6C, and Supplementary Table 4). This distribution suggests that the two origins are represented differently across DC developmental pathways at steady state.

**Fig. 6.**
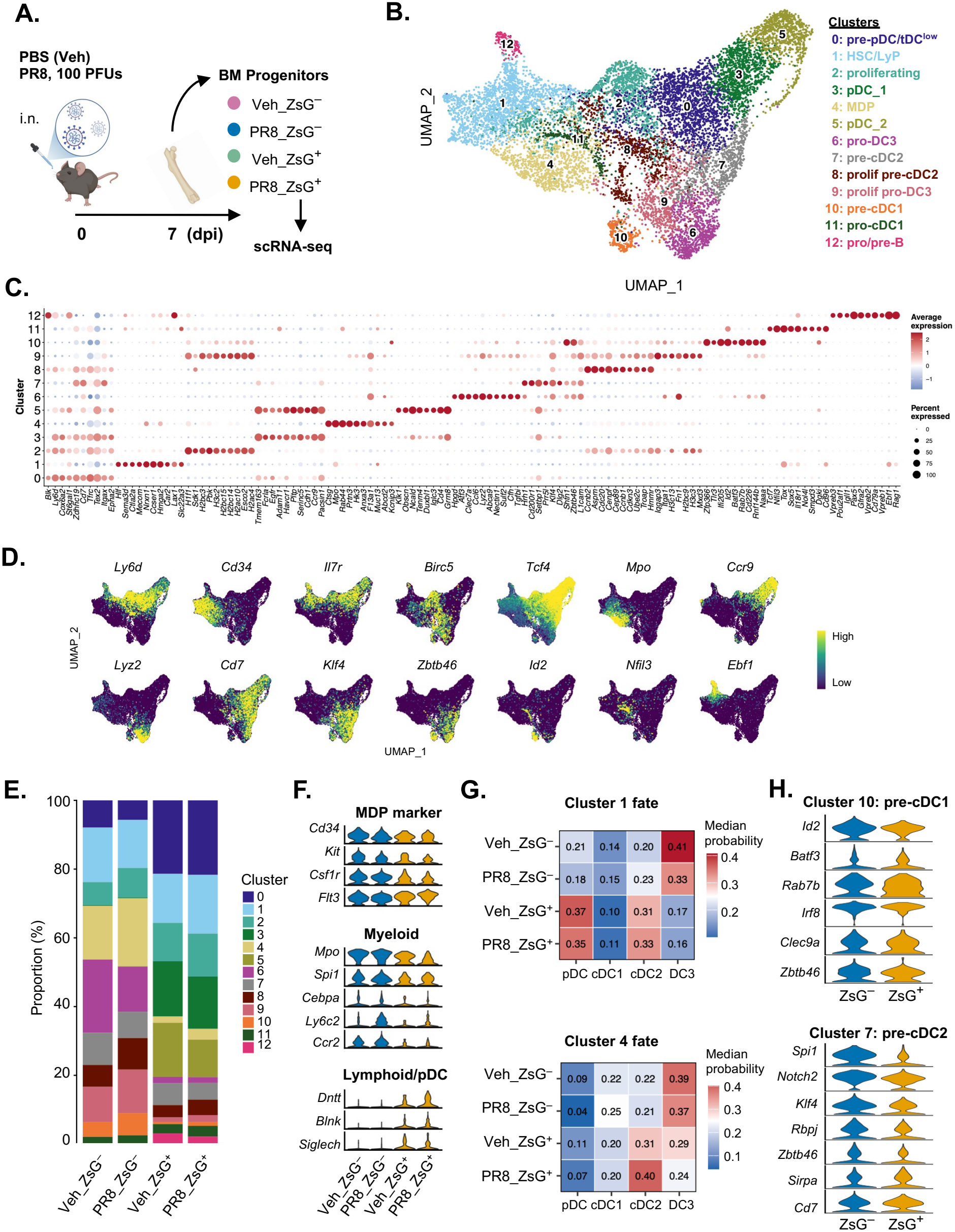
Influenza infection biases lymphoid progenitors toward the cDC2 lineage and increases the output of pre-cDC2s. (A) Schematic diagram of the scRNA-seq workflow. BM DC progenitors (Lin^−^CD16/32^−^CD135^+^) were sorted separately as ZsG^+^ and ZsG^−^ fractions from vehicle-treated and PR8-infected mice at 7 dpi and pooled in equal numbers. (B) Uniform manifold approximation and projection (UMAP) plot of scRNA-seq, colored by cluster. (C) Expression of the top 10 DEGs of each cluster. Dot color indicates average expression within the cluster; dot size indicates the percentage of cells expressing that gene. (D) Expression of lineage-defining genes. The color scale indicates expression from low (dark purple) to high (yellow). (E) Proportion of cells in each cluster for the four samples. Each bar represents 100% of the indicated sample. (F) Gene expression of MDP markers, myeloid lineage, and lymphoid/pDC in cluster 4, split by sample. (G) Predicted fate probabilities toward pDC, cDC1, cDC2, and DC3 lineages for cells in cluster 1 and cluster 4, inferred by FateID. Values are the median probability per group. (H) Expression of cDC1-associated genes in cluster 10 (c10) and cDC2-associated genes in cluster 7 (c7), in ZsG^−^ (blue) and ZsG^+^ (orange) cells.

Notably, PR8 infection increased the proportion of MDPs (c4) and of proliferating progenitors (c2, c8, c9) while decreasing their quiescent counterparts (c6, c7) in both the ZsG^+^ and ZsG^−^ compartments (Fig. 6E, S6C, and Supplementary Table 4). However, proliferation alone is unlikely to account for the subset-specific shifts described above fully. We reasoned that altered upstream lineage choice may also be involved. To test this, we examined c4, an upstream progenitor population displaying the MDP signature, and evaluated the transcriptional states and infection responses of ZsG^+^ and ZsG^−^ cells. Although both expressed MDP marker genes, they displayed pronounced lineage heterogeneity at steady state, with ZsG^−^ cells preferentially expressing myeloid transcripts and ZsG^+^ cells uniquely expressing lymphoid/pDC genes (Fig. 6F). PR8 infection further reinforced these priming states (Fig. 6F). Thus, ZsG^+^ progenitors in c4 represent atypical, lymphoid-primed MDP-like cells rather than classical MDPs. Infection may further amplify the transcriptional divergence between these two developmental origins.

Trajectory inference placed HSC/LyP upstream of the MDP and proliferating progenitors, which then branched into the DC lineages (Fig. S6D–E). While these trajectories establish the sequential order of differentiation, they do not reveal which lineage a given progenitor favors. To predict the progenitor fate, we used FateID (Herman et al., 2018) to score the lineage probability of each cell in pre-branching c1 and c4 (Fig. 6G and S6F). In c1, ZsG^−^ progenitors preferentially adopted a DC3 fate, whereas ZsG^+^ progenitors favored pDC and cDC2 fates, and infection did not alter baseline preference (Fig. 6G). In c4, however, infection selectively increased cDC2 bias in ZsG^+^ progenitors, whereas ZsG^−^ progenitors retained their strong DC3 bias (Fig. 6G). Neither cluster showed appreciable cDC1 bias, regardless of origin. Collectively, these results show that influenza infection shifts lymphoid progenitors toward the cDC2 lineage, and that this shift, together with progenitor proliferation, drives the expansion of lymphoid-derived pre-cDC2s.

Given this infection-induced bias, we next asked whether pre-cDC2s generated from the lymphoid pathway are transcriptionally equivalent to classical myeloid-derived counterparts. We first measured origin-associated divergence (ZsG^+^ versus ZsG^−^) across the developmental stages (Fig. S6G and Supplementary Table 5). Divergence was greatest in early progenitors (c1), proliferating (c2), and pre-pDC (c0) clusters, suggesting that these cells had not yet converged on a shared program, and least in the cDC1 lineage (c10, c11), where few genes distinguished the two origins (Fig. S6G). Notably, pre-cDC2 (c7) fell between these extremes. Although their transcriptomes differed by origin, key TFs and surface markers that define cDC2 identity, including *Klf4*, *Rbpj*, *Zbtb46*, *Sirpa*, and the lymphoid-associated marker *Cd7*, were expressed at comparable levels across origins, with only *Spi1* and *Notch2* modestly lower in ZsG^+^ cells (Fig. 6H). Thus, origin-associated transcriptional differences persist into the precursor stage without substantially affecting subset identity, suggesting that infection-mobilized lymphoid-derived pre-cDC2s largely resemble their myeloid-derived counterparts.

### TLR7 and STAT1 signaling are required for infection-induced production of lymphoid pre-cDC2s

We next asked whether a common TF regulatory network drives this convergence, and how infection rewires these transcriptional programs. Using single-cell regulatory network inference and clustering (SCENIC) (Aibar et al., 2017), we inferred regulon activity and identified regulons that align with the established roles of key TFs in hematopoietic progenitors, proliferation, pDC and cDC/DC3 subsets (Fig. S7A). Ordering cells along the pre-cDC2 trajectory revealed that cells from both origins shifted progressively from progenitor-associated to cDC2-associated regulons (Fig. 7A). No regulon was exclusive to either origin. The two origins differed instead in the kinetics of cDC2 regulon induction, which occurred earlier in ZsG^−^ than in ZsG^+^ cells, and in the induction of regulons not previously linked to cDC2 identity (Fig. S7B). Furthermore, IFN-associated regulon activity, including Stat1, Irf7, and Irf1, was higher at baseline in ZsG^+^ than in ZsG^−^ pre-cDC2s, particularly in c7 (Fig. 7A). Infection increased this activity in both origins, with a more pronounced increase in ZsG^+^ cells in both c7 and c8. The lymphoid pathway thus engages the IFN response module more strongly than the myeloid pathway, both at baseline and after infection.

**Fig. 7.**
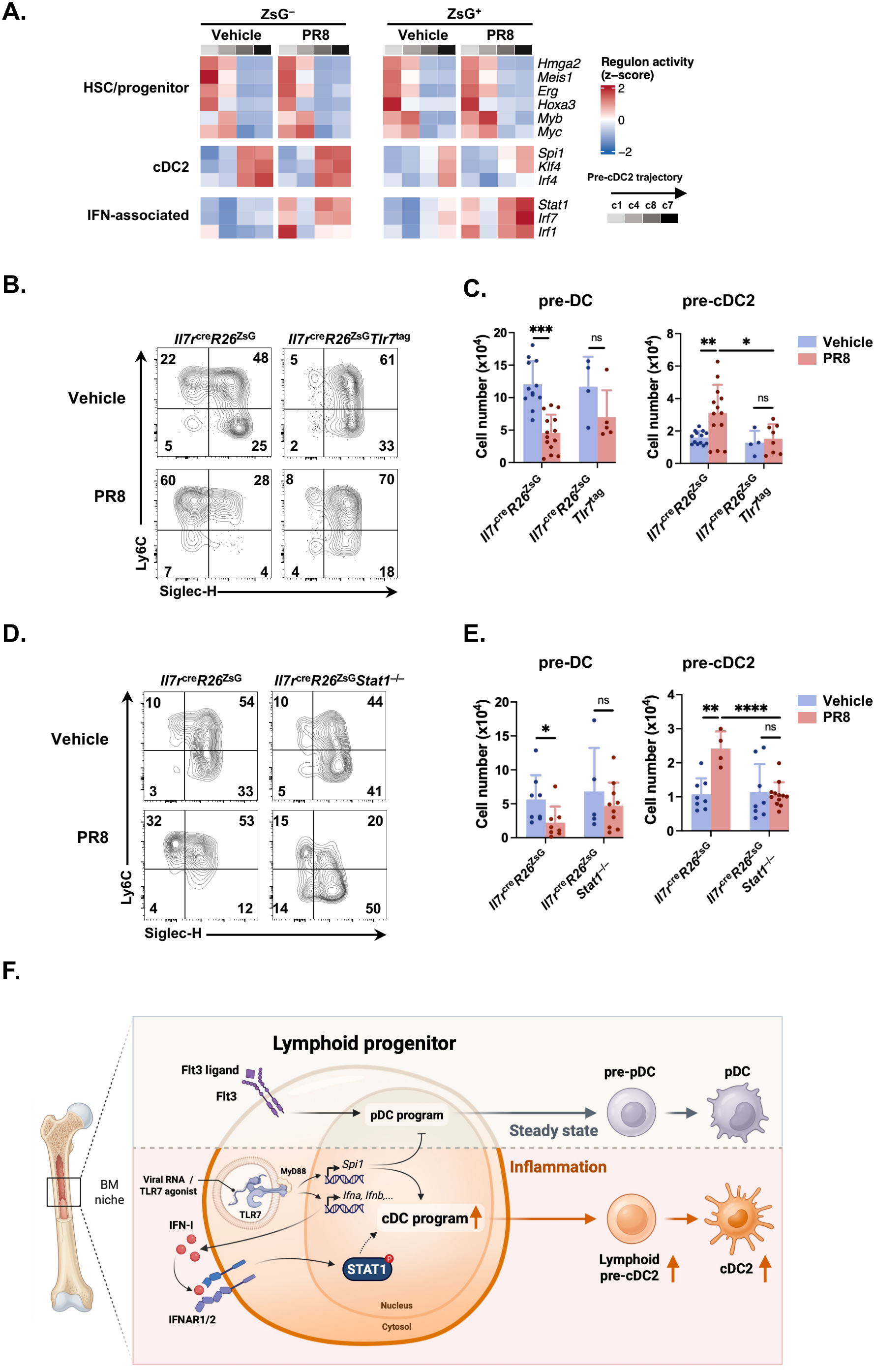
TLR7 and STAT1 are required for the infection-induced increase in lymphoid-derived pre-cDC2s. (A) Heatmap of z-scored SCENIC regulon activity (AUC) in ZsG^+^ and ZsG^−^ cells under vehicle and PR8 conditions. Columns are ordered along the pre-cDC2 trajectory. Rows are grouped into HSC/progenitor-, cDC2-, and IFN-associated regulons. (B–E) *Il7r^cre^R26^ZsG^* and *Il7r^cre^R26^ZsG^Tlr7^tag^* mice (B–C) or *Il7r^cre^R26^ZsG^Stat1^−/−^*mice (D–E) were infected i.n. with PR8 or left uninfected (vehicle). ZsG^+^ BM DC precursors were analyzed at 7 dpi. Representative plots showing ZsG^+^ BM pre-DCs (Siglec-H^+^Ly6C^−^), pre-cDCs (Siglec-H^+^Ly6C^+^), pre-cDC1s (Siglec-H^−^Ly6C^−^), and pre-cDC2s (Siglec-H^−^Ly6C^+^) (pre-gate: Lin^−^CD11c^+^MHC-II^−^ CD135^+^SIRPα^−^ZsG^+^) (B and D). Numbers of ZsG^+^ BM pre-DCs and pre-cDC2s are shown (C, *n* = 4–14; E, *n* = 4–12). Each symbol represents one mouse; bars indicate mean ± SD. Statistical significance was determined by two-tailed unpaired Student’s *t*-tests. *, *p* < 0.05; **, *p* < 0.01; ***, *p* < 0.001; ****, *p* < 0.0001; ns, not significant. (F) Schematic of DC development from lymphoid progenitors (LyPs) in the BM. Under steady-state conditions (top), FL-Flt3 signaling initiates a pDC-associated transcriptional program in LyPs, which differentiate through pre-pDCs into pDCs. During inflammation (bottom), viral RNA from ssRNA viruses or a synthetic TLR7 agonist activates endosomal TLR7, which signals through MyD88 to induce IFN-I gene expression. Secreted IFN-I then acts in an autocrine or paracrine manner through IFNAR1/2 to activate STAT1, promoting cDC2 development from LyPs through pre-cDC2 intermediates. Meanwhile, TLR7 signaling induces *Spi1* (which encodes PU.1), suppresses the pDC transcriptional program, and promotes the cDC transcriptional program. Created by BioRender.com

During intranasal IAV infection, virions are largely confined to the respiratory tract, and BM progenitors rarely encounter them directly; instead, they respond to systemic inflammatory signals induced by viruses or virus-derived PAMPs (Hermesh et al., 2010). The induction of IFN-associated regulons in LyPs suggests that upstream viral sensing redirects DC differentiation. While R848 selectively activates TLR7, influenza virus engages multiple pattern-recognition receptors (PRRs) other than TLR7 (Iwasaki and Pillai, 2014). To test whether increased lymphoid-derived pre-cDC2s require TLR7 during IAV infection, we infected *Il7r^cre^R26^ZsG^Tlr7^tag^* mice, where TLR7 signaling is incompetent (Chen, 2021), and TLR7-sufficient *Il7r^cre^R26^ZsG^* controls. Under steady-state conditions, *Il7r^cre^R26^ZsG^Tlr7^tag^* mice exhibited a normal distribution of ZsG^+^ DC precursors (Fig. 7B–C). Upon infection, *Il7r^cre^R26^ZsG^Tlr7^tag^* mice were protected from infection-induced weight loss (Fig. S7C). They were refractory to infection-induced changes in precursors, showing neither the reduction in ZsG^+^ pre-DCs nor the increase in ZsG^+^ pre-cDC2s (Fig. 7B–C), while ZsG^+^ pre-cDCs and pre-cDC1s were unchanged in both genotypes (Fig. S7D–E). These findings suggest that TLR7 sensing is essential for expanding lymphoid-derived pre-cDC2s during influenza infection.

Having established TLR7 as the upstream sensor, we next examined its downstream mediators. STAT1, a key transducer of IFN-I signaling, is required for TLR7-driven cDC differentiation from CLPs *in vitro* (Fig. 3F–G) and showed heightened regulon activity in LyPs *in vivo* (Fig. 7A). To determine whether STAT1 is required for TLR7-dependent rewiring, we infected *Il7r^cre^R26^ZsG^Stat1^−/−^* mice and STAT1-sufficient *Il7r^cre^R26^ZsG^* controls. Under vehicle treatment, STAT1 deficiency did not alter baseline precursor abundance (Fig. 7D–E and S7G–H). After infection, *Il7r^cre^R26^ZsG^Stat1^−/–^* mice lost more weight than infected controls (Fig. S7F), consistent with previous reports (Lee, 2017). In these mice, infection-induced expansion of ZsG^+^ pre-cDC2s was abolished, while ZsG^+^ pre-DC numbers remained unchanged (Fig. 7D–E). Infected *Il7r^cre^R26^ZsG^Stat1^−/−^* mice showed a decline in ZsG^+^ pre-cDCs and an aberrant accumulation of ZsG^+^ pre-cDC1s (Fig. S7G–H). Together, these findings suggest that the lymphoid pathway boosts cDC2 output during influenza infection in a TLR7- and STAT1-dependent manner.

## Discussion

A distinctive feature of DCs is their ability to arise from both myeloid and lymphoid lineages (Fogg et al., 2006; Onai et al., 2007; Naik et al., 2007), yet how inflammation reshapes cDC development in the BM to meet peripheral demand remains poorly understood. Here, we show that inflammation triggered by TLR agonists or ssRNA viruses selectively enhances cDC2 differentiation from LyPs. Inflammatory cues imposed an early transcriptional bias that routed differentiation through a pre-cDC2 intermediate, a shift that required TLR7-driven IFN-I signaling and was accompanied by the acquisition of the hallmark cDC regulatory circuitry. Our findings thus reveal plasticity in cDC development and identify the lymphoid pathway as an inducible source of cDCs during emergency hematopoiesis. Moreover, the dual developmental origins of DCs may provide flexibility in adjusting their production in response to inflammation (Fig. 7F).

Viral infection can alter cDC supply at multiple stages. At the progenitor stage, LCMV skews Lin^−^c-kit^int/lo^Flt3^+^ DC progenitors from pDC toward cDC development with a relative bias towards cDC2s (Jo et al., 2025); at the committed precursor stage, local IAV infection mobilizes BM pre-cDCs to infected lungs, supporting local cDC replenishment (Pereira Da Costa et al., 2023; Cabeza-Cabrerizo et al., 2021). Whether LyPs and MyPs contribute to these shifts remains unclear, as none of these studies distinguished progenitors by origin. HSV-1 infection has likewise been shown to promote DC differentiation from CLPs at the expense of B cells *in vitro* (Welner, 2008), underscoring the capacity of LyPs to generate DCs. Which DC subsets are preferentially affected *in vivo*, however, and through which intermediate precursors, has not been addressed.

Our results showed that TLR7 ligation and IAV infection preferentially enhanced cDC2 production through the lymphoid pathway. *In vivo* LyP tracing localized this bias to the BM, where lymphoid-derived pre-cDC2s increased, whereas myeloid-derived counterparts remained unchanged. Inflammatory signals therefore do not enhance DC differentiation equally across progenitor origins and DC subsets; instead, the lymphoid pathway is selected to supply cDC2s as demand rises. What underlies this differential response remains unclear. One possibility is that progenitors of different origins adopt distinct developmental programs; myeloid, but not lymphoid, MDP-like cells carried a strong monocytopoiesis-associated transcriptional signature, in keeping with reports that IAV infection drives emergency myelopoiesis and increases monocyte and neutrophil production from MyPs (Khan et al., 2025; Lin et al., 2023). Although we did not directly assess myeloid cell production, MyPs and LyPs may play complementary roles in replenishing immune cells during infection, with MyPs supporting myelopoiesis and LyPs replenishing cDC2 under emergency hematopoiesis.

Alternatively, lymphoid-derived cDC2s may arise through direct conversion of pDCs, which acquire cDC2-like properties during LCMV infection or after TNF exposure (Zuniga et al., 2004; Liou et al., 2008; Arroyo Hornero et al., 2025). This possibility is particularly relevant to our fate-mapping approach, where *Il7r*-Cre labels both lymphoid progenitors and pDCs, making it difficult to distinguish altered progenitor differentiation from pDC conversion. However, in vitro culture and in vivo adoptive transfer experiments demonstrated that all LyP subsets could give rise to cDC2s after TLR7 stimulation, suggesting that LyPs have an intrinsic capacity to differentiate into cDC2s. Supporting this, scRNA-seq analysis showed transcriptional rewiring from pDC- to cDC-associated programs in LyPs, and trajectory analysis placed pre-cDC2s downstream of uncommitted LyPs and proliferating intermediates. Although our findings identified a progenitor-to-cDC2 pathway, we cannot exclude pDC-to-cDC2 conversion during infection.

The effects of IFN-I on DC development are context-dependent. Under homeostatic conditions, tonic IFN-I signaling supports pDC differentiation and function (Chen, 2013; Li et al., 2011), whereas sustained or elevated IFN-I exposure during infection or TLR stimulation reduces splenic pDC abundance and limits pDC generation from BM progenitors. How progenitors respond to IFN-I may further depend on their intrinsic properties. Consistent with this, SCENIC analysis revealed a higher baseline IFN-responsive transcriptional activity in LyPs than in MyPs, suggesting that LyPs are more sensitive to homeostatic IFN-I stimulation. Viral challenge strongly induced IFN regulons, including STAT1, in both progenitor populations, yet their developmental outcomes diverged, with LyPs accounting for most of infection-driven cDC2 production. Progenitor-intrinsic programs therefore appear to shape the responses of progenitors to a shared IFN-I signal. Previous work has shown that IFN-I promotes monocytopoiesis by upregulating M-CSFR in MyPs in a STAT1-dependent manner during IAV infection (Lin et al., 2023). Our scRNA-seq data similarly showed that infection primed MyPs toward a monocytic program. In contrast, LyPs lacked this monocyte-biased program and might be more permissive to cDC differentiation. Thus, beyond its role in antiviral defense, IFN-I acts as a developmental cue that shapes distinct progenitor fates during infection.

PU.1, a lineage-determining TF that promotes cDC development while inhibiting pDC differentiation, may link IFN-I signaling to progenitor fate (Chopin, 2019). In human hematopoietic progenitors, IFN-α has been shown to induce PU.1 expression by occupying IRF motifs (Lama et al., 2026). A similar mechanism may operate in mouse progenitors: TLR7 stimulation upregulated *Spi1* within 24 h of CLP differentiation and shifted DC output *in vitro* in an IFN-I-dependent manner. TLR7-induced IFN-I signaling may thus promote PU.1 expression and thereby redirect DC output from LyPs, although whether PU.1 is required for this developmental shift remains to be determined. Although direct exposure of CLPs to IAV impaired their capacity to generate pDCs *in vitro*, IAV infection did not significantly reduce pDC abundance in vivo. One possible explanation is that CLPs encounter different signals in the two settings: in culture, the virus directly infects CLPs, whereas during *in vivo* infection BM progenitors are likely influenced by lung-derived effector molecules, such as IFN-I, rather than by IAV itself (Hermesh et al., 2010). Alternatively, because *Il7r*-Cre fate mappers do not permit tracing LyP-derived pDCs specifically, the unaltered pDC numbers may reflect compensatory mechanisms, such as local turnover or recruitment, masking an underlying developmental defect (Swiecki, 2011; Zhan et al., 2016).

cDC1 generation from LyPs during inflammation appeared to depend largely on the experimental context and the nature of the inflammatory stimuli. TLR7 activation increased cDC1 output both *in vitro* and *in vivo* by fate-mapping, but this effect was not recapitulated after adoptive transfer, in which splenic cDC1 production from transferred CLPs was impaired. Two features of the transfer setting may account for this: γ-irradiation alters the hematopoietic environment of the recipient mice, and transferred progenitors must home to and compete for niches that are already occupied. Either constraint may limit the contribution of CLPs to cDC1 production. In addition, LyPs do not support cDC1 development in response to all inflammatory signals: neither TLR2 nor TLR4 engagement nor exposure to IAV or VSV unlocked cDC1 potential. By contrast, all tested inflammatory stimuli uniformly enhanced cDC2 generation from LyPs. Lymphoid-derived DC differentiation may therefore be divergently regulated during inflammation, with cDC1 specification requiring specific signaling within permissive environments, whereas a broader range of inflammatory cues robustly enhances cDC2 development.

Myeloid- and lymphoid-derived cDCs display similar transcriptional profiles, although the latter retain traces of lymphocyte-associated transcripts (Kanayama et al., 2025; Helft et al., 2017). By profiling progenitors genome-wide along the cDC2 developmental pathway, we found that transcriptional differences between lymphoid and myeloid origins progressively diminished as progenitors advanced to the pre-cDC stage. Lymphoid-derived pre-cDC2s showed slightly lower *Spi1* and *Notch2,* yet otherwise acquired a profile broadly comparable to their myeloid-derived counterparts, suggesting that a shared pre-cDC2 identity is established in the BM before these cells enter peripheral tissues.

Although lymphoid- and myeloid-derived progenitors converged transcriptionally at the pre-cDC2 stage, their TF regulation was not fully concordant. Along the lymphoid developmental trajectory, cDC2-associated regulon activity emerged later. Additional regulons also differed in activity between the two origins, but their roles in cDC2 development remain undefined. A shared pre-cDC2 identity can therefore be established despite differences in underlying regulatory programs. A similar dissociation was evident in TLR7-driven cDC development, in which TLR7 stimulation promoted a cDC-enriched gene signature in CLPs without coordinately inducing canonical cDC-lineage TFs.

Together, our results show that acute inflammation shifts progenitor fate, altering the source and composition of newly generated DCs. This perspective extends to the design of TLR-based vaccine adjuvants and provides a basis for tuning DC output in other inflammatory settings, such as autoimmune or chronic inflammatory diseases.

## Materials and Methods

### Mice

All animals were bred and maintained under specific pathogen-free conditions in the Laboratory Animal Center, National Taiwan University College of Medicine, an AAALAC-accredited facility. Mice used in this study were on the C57BL/6 background and 6–8 weeks old. C57BL/6J (CD45.2) mice were purchased from the National Center for Biomodels (NCB, Taiwan), and B6.SJL-*Ptprc*^a^ *Pepc*^b^/BoyJ (CD45.1; The Jackson Laboratory, Stock No. 002014) congenic mice were maintained in-house. Both were used as donors and recipients in adoptive transfer and co-culture experiments. *Myd88*^f/f^ mice (Stock No. 008888) and *Tie2*^cre^ (Stock No. 008863) were purchased from The Jackson Laboratory. *Rosa26*^LSL-ZsGreen^ (*R26*^ZsG^) mice were kindly provided by Dr. Ivan Dzhagalov (Institute of Microbiology and Immunology, National Yang Ming Chiao Tung University, Taipei, Taiwan) (Madisen et al., 2010). *Ifnar1*^−/−^ (Chen, 2013), *Stat1*^−/−^ (Durbin et al., 1996), *Tlr7*^t/t^ (Chen, 2021), and *Il7r*^cre^ mice (Schlenner, 2010) have been described previously. To generate the fate-mapping reporter mice, *Il7r*^cre^ mice were crossed with *R26*^ZsG^ mice to generate *Il7r*^cre^*R26*^ZsG^ reporter mice, which were further crossed with *Tlr7*^t/t^ or *Stat1*^−/−^ mice to generate *Il7r*^cre^*R26*^ZsG^ x *Tlr7*^t/t^ and *Il7r*^cre^*R26*^ZsG^ x *Stat1*^−/–^ mice. To generate *Tie2*^cre^*Myd88*^f/f^ mice, *Tie2*^cre^ mice were crossed with *Myd88*^f/f^ mice. Littermates carrying the wild-type allele were used as controls in all experiments, and age- and sex-matched mice were compared throughout. Procedures and the use of the animals were reviewed and approved by the Institutional Animal Care and Use Committee (Permit Number: 20230524). All infection experiments were performed under animal biosafety level 2 (ABSL-2) conditions.

### Preparation of single-cell suspensions

The BM was collected from the femur and tibia, and the spleen and lymph nodes were crushed using the back end of a sterile 3 mL syringe. Lung tissue was cut into small pieces and then digested with collagenase IV (1.25 mg/mL, Worthington) and DNase I (0.2 mg/mL, Roche) in Hanks’ Balanced Salt Solution (HBSS) for 1 h at 37°C. All suspensions except those from lymph nodes were subjected to red blood cell (RBC) lysis with ammonium chloride–potassium bicarbonate (ACK) lysis buffer. Suspensions were then filtered through a 70-μm cell strainer (BD Biosciences) and resuspended in sorting buffer (2% FBS and 5 mM EDTA in PBS) or FACS buffer (0.5% FBS and 0.1% NaN_3_ in PBS). Single-cell suspensions were counted with a hemocytometer using trypan blue exclusion.

### Isolation of progenitors

To prepare BM cells for sorting, cells were first incubated with an Fc blocker, anti-CD16/32 antibody (clone 2.4G2; hybridoma supernatant) for 20 min at 4°C, except for CMP preparations. Cells were then stained with fluorescently conjugated antibodies (Supplementary Table 1) in sorting buffer, and sorting was carried out using the BD FACSAria III cell sorter. Lineage (Lin) markers for progenitors included CD3, CD8, CD19, B220, NK1.1, CD11b, MHC-II, TER-119, and Gr-1. Progenitors were identified using the following markers: CMPs (Lin^−^CD127^−^CD117^+^Sca-1^−^CD16/32^int^CD34^int^); CDPs (Lin^−^CD115^+^CD127^−^CD117^int^CD135^+^); CLPs (Lin^−^CD127^+^CD115^−^CD117^int^Sca-1^int^); ALPs (Lin^−^ CD127^+^CD115^−^CD117^int^CD135^+^Ly6D^−^Siglec-H^−^); BLPs (Lin^−^CD127^+^CD115^−^ CD117^int^CD135^+^Ly6D^+^Siglec-H^−^); pre-pDCs (Lin^−^CD127^+^CD115^−^CD117^int^CD135^+^Ly6D^+^Siglec-H^+^).

### Flow cytometry

Cells were gently mixed with an Fc blocker in FACS buffer for 15 min at 4°C, followed by staining with an anti-XCR1 antibody for 20 min at 37°C. Cells were then incubated with a cell viability dye (propidium iodide; BioLegend) and the remaining antibody cocktail for 20 min at 4°C in the dark. All antibodies used in this study are listed in Supplementary Table 1.

For FL-driven differentiation in vitro, pDCs were defined as live, CD11c^int^B220^+^CD11b^−^; and cDCs as live, CD11c^hi^B220^−^CD11b^+^; within cDCs, cDC1s were CD24^+^SIRPα^−^ and cDC2s were CD24^−^ SIRPα^+^. In lymphoid organs, pDCs were defined as live, CD45.2^+^Lin^−^B220^+^SiglecH^+^ and cDCs as live, CD45.2^+^Lin^−^CD64^−^CD11c^+^MHC-II^+^, with cDC1s (XCR1^+^SIRPα^−^) and cDC2s (XCR1^−^SIRPα^+^); lineage markers included CD3, CD19, Gr-1, and NK1.1. Subsets of DC precursors were defined as previously described (Rodrigues, 2024; Schlitzer, 2015): pre-DCs (Lin^−^CD11c^+^MHCII^−^ CD135^+^SIRPα^−^Siglec-H^+^Ly6C^−^), pre-cDCs (Lin^−^CD11c^+^MHCII^−^CD135^+^SIRPα^−^Siglec-H^+^Ly6C^+^), pre-cDC1s (Lin^−^CD11c^+^MHCII^−^CD135^+^SIRPα^−^Siglec-H^−^Ly6C^−^), and pre-cDC2s (Lin^−^CD11c^+^MHCII^−^ CD135^+^SIRPα^−^Siglec-H^−^Ly6C^+^); lineage markers included CD3, CD19, Gr-1, NK1.1, B220, and TER-119. In freshly isolated BM, ALPs, BLPs, and pre-pDCs were identified within Lin^−^ CD127^+^CD115^−^CD117^int^CD135^+^ cells as Siglec-H^−^Ly6D^−^, Siglec-H^−^Ly6D^+^, and Siglec-H^+^Ly6D^+^, respectively. In cultured cells, the same subsets were identified within Lin^−^CD127^+^CD115^−^CD117^int^ cells; CD135 was excluded from the gating strategy because the receptors were occupied and internalized by FL in the culture medium, precluding reliable staining. Data were acquired using Canto II (BD Bioscience), Fortessa (BD Bioscience), or Northern Lights (Cytek Bioscience) spectral analyzers and analyzed using FlowJo (FlowJo, LLC) software.

### *In vitro* DC differentiation

Sorted progenitors (2 × 10^4^ cells/well) were cultured in RPMI 1640 medium supplemented with 10% FBS, 100 ng/mL Flt3 ligand (FL, homemade), and stimulated with 15 or 100 ng/mL R848 (Enzo Life Sciences Cat. No. ALX-420-038-M025), 1 µg/mL Pam_3_CSK4 (PAM; InvivoGen Cat. No. Vac-pms), or 10 µg/mL lipopolysaccharide (LPS; *Escherichia coli* O111:B4; Sigma-Aldrich Cat. No. L4391) in 96-well U-bottom plates. After 2 days of stimulation, cells were washed twice, and fresh medium containing only FL was added; on day 3, an additional FL-containing medium was added. On day 6, cells derived from progenitors were harvested, stained, and analyzed by flow cytometry.

For co-culture experiments, sorted CLPs (2 × 10^4^ cells/well) from WT CD45.1^+^ and *Tie2*^cre^*Myd88*^f/f^ CD45.2^+^ mice were co-cultured at a 1:1 ratio or cultured separately as controls under standard culture conditions plus R848 (100 ng/mL) for the first 2 days in 96-well U-bottom plates. On day 6, cells were harvested, and DC subsets (pDCs, cDC1s, cDC2s) were quantified by flow cytometry using the previously described gating strategy.

### *In vivo* R848 treatment

Mice received two consecutive intraperitoneal (i.p.) injections of R848 (150 μg per injection) on days -1 and 0. Control mice were treated in parallel with an equal volume of PBS containing the corresponding concentration of DMSO. To analyze DC precursors, mice were euthanized on day 2 and BM cells were harvested. To analyze mature DC subsets, mice were euthanized on day 5, and spleen and lymph nodes were harvested. Frequencies and total numbers of DCs and their progenitors were quantified by flow cytometry.

### Adoptive cell transfer

CD45.1 congenic recipient mice received sub-lethal irradiation (6 Gy) one day before adoptive cell transfer. Subsequently, 5 × 10^4^ CLPs isolated from CD45.2^+^ donor mice were intravenously transferred into the irradiated recipients, followed by consecutive i.p. injections of R848 (150 μg per injection). Five days post-transfer, donor-derived DCs in the spleen were analyzed by flow cytometry.

### Viral infection

Influenza A virus (IAV; strain A/Puerto Rico/8/34 [PR8]) was kindly provided by Dr. Hung-Chih Yang (Graduate Institute of Microbiology, National Taiwan University College of Medicine, Taipei, Taiwan), and vesicular stomatitis virus (VSV; Indiana strain) was used as previously described (Tsai and Lee, 2018). For IAV infection *in vitro*, 2 × 10^4^ purified CLPs were infected with the PR8 strain at an MOI of 4. Cells were infected in serum-free RPMI containing 100 ng/mL FL and 2 μg/mL TPCK-treated trypsin for 2 h, after which 10% FBS was added. For *in vitro* VSV infection, VSV was heat-inactivated at 55℃ for 30 min. Progenitors were infected with heat-inactivated VSV at an MOI of 100 and cultured in complete RPMI medium in the presence of FL. Two days later, cells were washed twice, and fresh medium containing FL was added up to 100 μl; on day 3, an additional 100 μl of medium with FL was added. Four days later, the progeny were analyzed by flow cytometry. For *in vivo* IAV infection, mice were intranasally (i.n.) infected with 100 PFU of PR8 in 20 μl PBS under isoflurane anesthesia. Age- and sex-matched mice received the same volume of PBS as vehicle controls. Body weight was monitored at intervals up to 16 days post-infection (dpi) and expressed as a percentage of initial weight. Mice were euthanized at 3, 5, and 7 dpi as indicated, and single-cell suspensions from lung-draining mediastinal lymph nodes (dLN), lungs, and bone marrow were prepared and analyzed by flow cytometry.

### Cytokines measurement

Culture supernatants of CLPs cultured in FL, with or without R848 treatment for 48 h, were collected and assessed using a LEGENDplex™ mouse anti-viral response panel kit (BioLegend). The results were obtained by flow cytometry and analyzed using LEGENDplex™ Data Analysis Software Suite (BioLegend).

### RNA extraction and RT-QPCR

Sorted CLPs (40,000/well) were cultured in the medium containing FL, with or without R848 (100 ng/mL), in 96-well U-bottom plates. The levels of IFN-I and the interferon-stimulated genes (ISGs) were measured at 1, 4, and 6 h after treatment. CLPs were treated for 6, 24, and 48 h to detect genes specific to DCs. RNA was extracted using the Direct-zol RNA microprep kit (Zymo Research), and cDNA was synthesized using the SensiFAST cDNA synthesis kit (Bioline). cDNA was quantified using a QuantStudio 3 real-time PCR machine (Thermo Fisher). The relative expression was normalized with the *Rpl7* gene. Primer sequences are listed in **Supplementary Table 2**.

### Bulk RNA sequencing and data analysis

Sorted CLPs were stimulated with FL or FL+R848 for 6 h and 48 h. After stimulation, cells were stained with propidium iodide (PI, BioLegend), and 500 viable CLPs (PI^−^) were sorted again directly into lysis buffer in a PCR tube. Total RNA was extracted, and the library was prepared using the SMART-Seq Stranded Kit according to the manufacturer’s instructions (TAKARA #634442). Library quality was evaluated on the Qsep 100 DNA/RNA Analyzer (BiOptic), and sequencing was performed on the Illumina NovaSeq 6000 platform. For data analysis, base calling was performed with CASAVA to generate raw reads in FASTQ format. Read quality was assessed with FastQC and MultiQC, and raw paired-end reads were filtered by Trimmomatic (v0.38) to remove low-quality reads, adaptor sequences, and poor-quality bases. Clean reads were aligned to the mouse reference genome (GRCm38) with HISAT2 (v2.1.0), and reads mapped to individual genes were counted with FeatureCounts (v2.0.0). Relative log expression (RLE) normalization and differential expression analysis were performed using DESeq2 (v1.26.0) on biological replicates, using a negative binomial distribution model; *P*-values were adjusted using Benjamini and Hochberg’s procedure. Genes with an adjusted *P*-value < 0.05 and |log_2_ fold change| ≥ 1 were defined as differentially expressed. Gene ontology enrichment analysis of DEGs was performed using clusterProfiler (v3.14.3). Canonical pathway and upstream regulator analyses were performed using QIAGEN Ingenuity Pathway Analysis (QIAGEN Digital Insights, RRIS: SCR_008653). Gene set enrichment analysis was performed with GSEA software (version 4.3.2, Broad Institute) using gene set permutation, 1,000 permutations, and the signal-to-noise ranking metric. The pre-pDC and pre-cDC signature gene sets were obtained from Dress et al. (Dress, 2019), and the pDC and cDC signature gene sets from Chopin et al. (Chopin, 2019).

### Single-cell RNA sequencing (scRNA-seq)

*Il7r*^cre^*R26*^ZsG^ mice were infected i.n. with PR8 or left uninfected (Veh). At 7 d.p.i., BM cells were harvested, and DC progenitors were sorted on a FACSAria III as live Lin (CD3, CD19, NK1.1, Gr-1, F4/80, and Siglec-F)^−^CD16/32^−^CD135^+^ cells, further separated by ZsGreen expression into four populations: Veh_ ZsG^−^, Veh_ ZsG^+^, PR8_ ZsG^−^, and PR8_ ZsG^+^. Sorted cells were immediately fixed with the Evercode Cell Fixation v3 Kit (Parse Biosciences) according to the manufacturer’s instructions and stored at -80℃ until library preparation. Equal numbers of cells from the four sorted populations were barcoded in separate wells of the round 1 plate and processed through the Evercode Whole Transcriptome Mini v3 kit (Parse Biosciences), targeting 20,000 barcoded cells. Library size distribution was assessed on the Qsep 100 DNA/RNA Analyzer (BiOptic), and libraries were quantified with the Qubit dsDNA HS Assay Kit (Thermo Fisher Cat. No. Q32851) before sequencing. Libraries were sequenced on a NovaSeq 6000 (Illumina) in paired-end mode to a mean depth of 44,192 reads per cell, with a median of 2,494 genes detected per cell.

### scRNA-seq data processing

FASTQ files were processed using the TrailmakerTM Pipeline module (https://app.trailmaker.parsebiosciences.com/; pipeline v1.9.0, Parse Biosciences), which performs barcode correction, read alignment, read deduplication, and transcript quantification. Reads were aligned to the mouse GRCm39 (Ensembl release 109) reference genome supplemented with the ZsGreen sequence. Cells were filtered per sample in the Trailmaker Insights module based on minimum UMI counts (661–1,107), mitochondrial transcript fractions (<2.0–2.8%), the gene-UMI relationship, and doublet probability (scDblFinder), resulting in the retention of 11,112 cells.

### scRNA-seq bioinformatic analysis

The filtered Seurat object was downloaded from Trailmaker and analyzed in R (version 4.4.2) with Seurat (version 5.5.1). Ensembl identifiers were converted to gene symbols (Ensembl release 109). Data were log-normalized, and the top 2,000 variable genes were scaled, with S and G2M scores regressed out to keep the cell cycle from dominating the principal components (clustering was comparable without regression). Principal components were computed, and the four samples were integrated with Harmony (version 2.0.5). UMAP and Leiden clustering (resolution 0.8) were performed on the first 20 Harmony dimensions, which gave 13 clusters. SingleR (version 2.8.0) was used to compare clusters with published reference datasets (Zhu et al., 2025; Liu, 2023; Rodrigues, 2024), and cluster identities were assigned manually based on differentially expressed genes in each cluster. Differential gene expression analysis was performed using the Wilcoxon rank-sum test, and *P* values were adjusted by the Benjamini-Hochberg method; genes with adjusted *P* < 0.05 were considered differentially expressed. Two independent algorithms were used to infer developmental trajectories. Monocle3 (version 1.3.7) was applied with the Seurat clusters and UMAP embedding transferred without re-clustering, and the principal graph was learned with the following parameters: use_partition = FALSE, close_loop = TRUE, minimal_branch_len = 10. HSCs within cluster 1 were set as the root for pseudotime ordering. Slingshot (version 2.14.0) was run on the first 20 Harmony dimensions with cluster 1 as the start cluster, providing an independent assessment of lineage structure. Fate probabilities toward pDC, cDC1, cDC2, and DC3 were calculated with FateID (version 0.2.2) using 2,000 variable genes. Regulon activity was inferred with SCENIC (version 1.3.1), using GRNBoost2 for network inference, RcisTarget with the mm10 v10nr_clust ranking databases (500 bp and 10 kb around the TSS) for motif enrichment, and AUCell for scoring. The pro/pre-B cluster was excluded from the fate and regulon analyses owing to its proximity to the HSC and lymphoid progenitor clusters.

### Statistical analysis

Statistical analyses were performed using GraphPad Prism software (version 10). All values are shown as mean ± SD, with each point representing one biological replicate. Two groups were compared by a two-tailed unpaired Student’s *t*-test, and three or more groups by one-way ANOVA followed by Tukey’s multiple comparison test. Comparisons involving groups with fewer than three biological replicates are shown without statistical testing. *P* < 0.05 was considered significant.

### Data availability

Bulk RNA-seq data has been deposited in the Gene Expression Omnibus database under accession number GSE356587. Single-cell RNA-seq data has been deposited in the Gene Expression Omnibus database under accession number GSE355862.

## Acknowledgments

We thank the Flow Cytometric Analyzing and Sorting Core of the First Core Laboratory, National Taiwan University College of Medicine, for cell sorting, and the staff of the Second Core Laboratory, Department of Medical Research, National Taiwan University Hospital, for technical support for bulk RNA-seq. This work was supported by grants from the National Science and Technology Council, Taiwan (NSTC-113-2320-B-002-031-MY3). The authors have no conflicting financial interests.

---

**Fig. S1.**
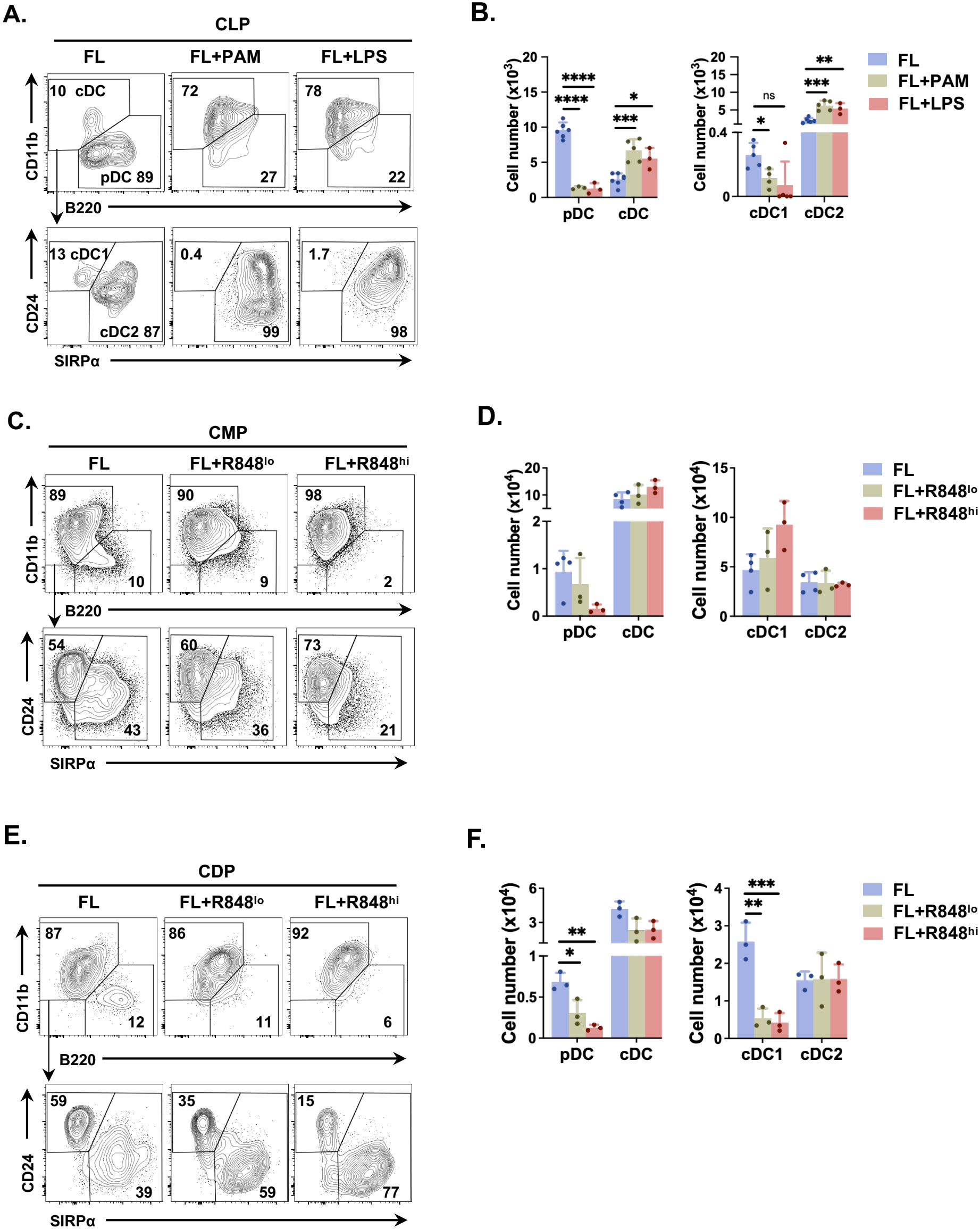
Differential effects of TLR agonists on the reprogramming of DC development from myeloid and lymphoid progenitors. (A–B) CLPs were cultured with FL, FL+Pam_3_CSK_4_ (PAM), or FL+LPS for 2 days, then cultured in FL-only medium for an additional 4 days. Representative plots showing CLP-derived pDCs and cDCs (pre-gate: CD11c^int/+^), and cDC subsets (pre-gate: CD11c^int/+^B220^−^CD11b^+^) on day 6 (A). Numbers for each population are shown (B, *n* = 3–7). Each dot represents an individual experiment; bars indicate mean ± SD. Statistical significance was determined by one-way ANOVA.*, *p* < 0.05; **, *p* < 0.01; ***, *p* < 0.001; ****, *p* < 0.0001; ns, not significant. (C–D) CMPs were cultured with FL or FL+R848 (R848^lo^: 15 ng/mL; R848^hi^: 100 ng/mL) for 2 days, then cultured in FL-only medium for an additional 4 days. Representative plots showing CMP-derived pDCs and cDCs (pre-gate: CD11c^int/+^), and cDC subsets (pre-gate: CD11c^int/+^B220^−^CD11b^+^) on day 6 (C). Numbers for each population are shown (D, *n* = 3–4). Each dot represents an individual experiment; bars indicate mean ± SD. Statistical significance was determined by one-way ANOVA. ns, not significant. (E–F) Same as in (C), except that CDPs were cultured. Numbers for each population are shown (F, *n* = 3). Each dot represents an individual experiment; bars indicate mean ± SD. Statistical significance was determined by one-way ANOVA. *, *p* < 0.05; **, *p* < 0.01; ***, *p* < 0.001; ns, not significant.

**Fig. S2.**
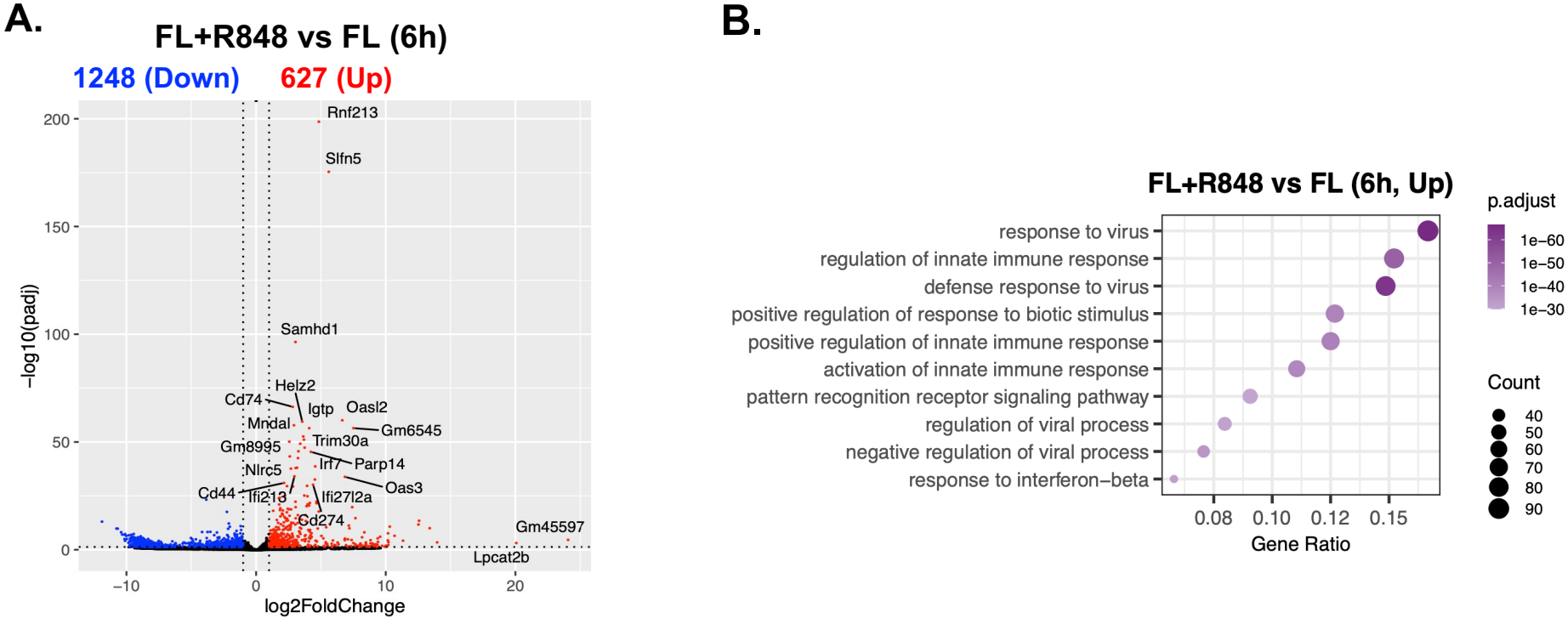
Transcriptomic profiling of CLPs upon TLR7 stimulation. (A) Volcano plot comparing FL and FL+R848 after 6 h. Genes with adjusted *P* < 0.05 and fold change ≥ 2 or ≤ −2 are shown in red (upregulated) and blue (downregulated); genes with adjusted *P* < 10^-6^ are labeled. (B) Gene Ontology (GO) enrichment analysis of upregulated genes in FL+R848 versus FL for 6 h. The top 10 GO terms, ranked by adjusted p-value, are shown.

**Fig. S3.**
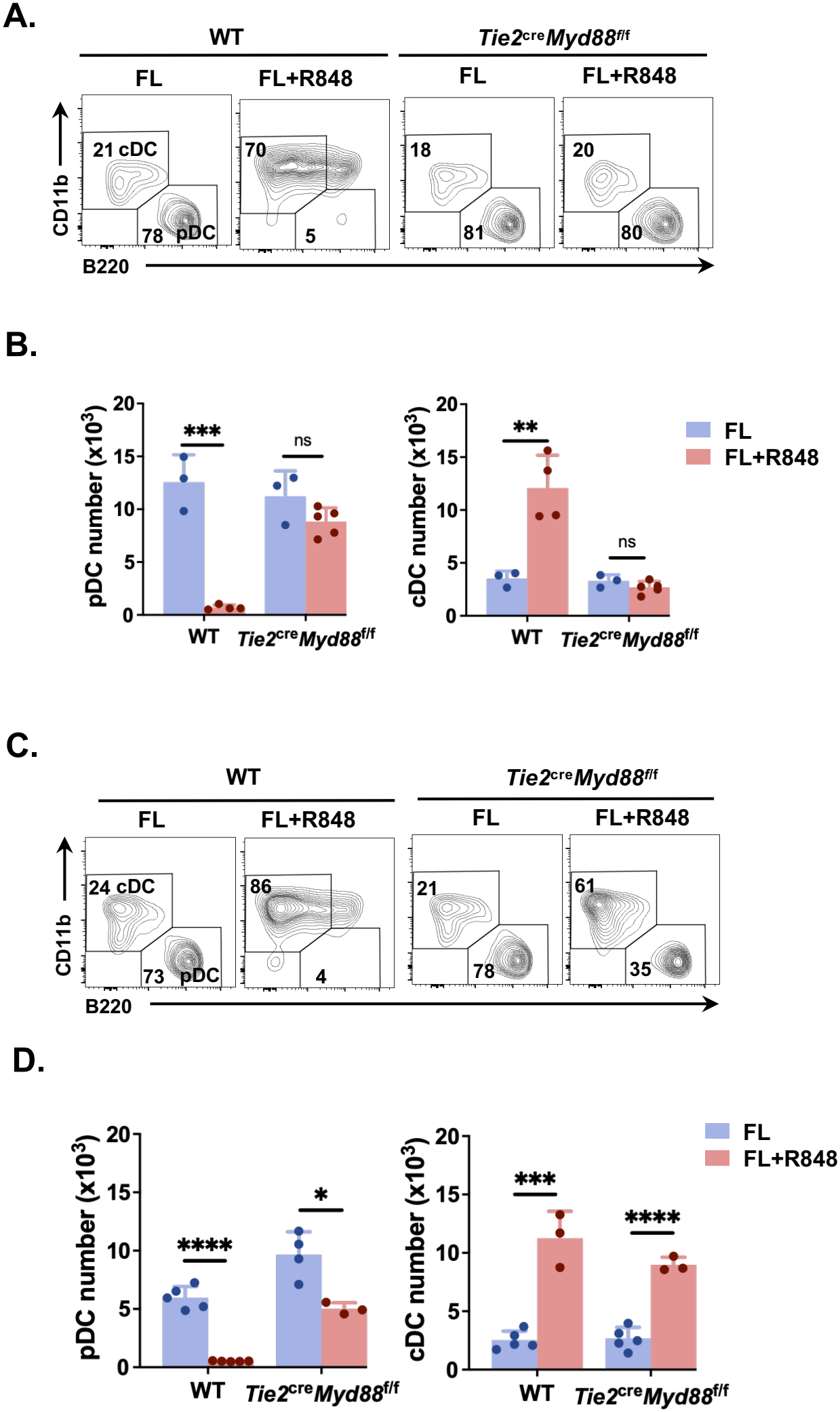
Secondary signaling events downstream of TLR7 are involved in reprogramming of DCs from CLPs. (A–B) CLPs from WT CD45.1 and *Tie2*^cre^*Myd88^f^*^/f^ CD45.2 mice were cultured separately and treated with FL or FL+R848 for 2 days, then cultured in FL-only medium for an additional 4 days. Representative plots showing CLP-derived pDCs and cDCs (pre-gate: CD11c^int/+^) on day 6 (A). Numbers for each population are shown (B, *n* = 3–5). Each symbol represents an individual experiment; bars indicate mean ± SD. Statistical significance was determined by two-tailed unpaired Student’s *t*-tests. **, *p* < 0.01; ***, *p* < 0.001; ns, not significant. (C–D) Same as in (A), except that CLPs from WT CD45.1 and *Tie2*^cre^*Myd88^f^*^/f^ CD45.2 mice were co-cultured. Representative plots showing CLP-derived pDCs and cDCs (pre-gate: CD11c^int/+^) on day 6 (C). Numbers for each population are shown (D, *n* = 3–5). Each symbol represents an individual experiment; bars indicate mean ± SD. Statistical significance was determined by one-way ANOVA. *, *p* < 0.05; ***, *p* < 0.001; ****, *p* < 0.0001.

**Fig. S4.**
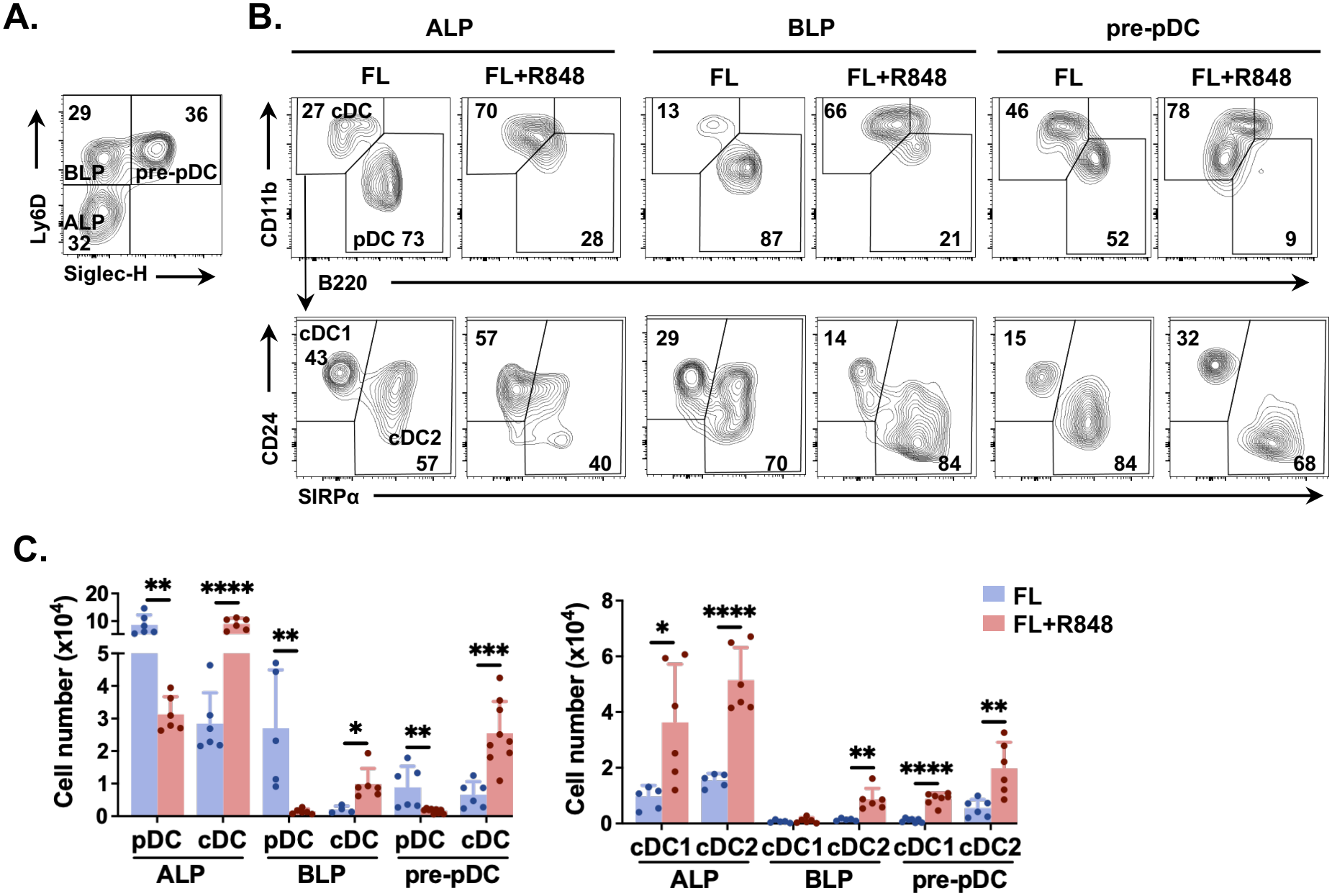
Phenotypic characterization of progenitors and precursors. (A) Subsets in lymphoid progenitors, including ALPs (Siglec-H^−^Ly6D^−^), BLPs (Siglec-H^−^Ly6D^+^), and pre-pDCs (Siglec-H^+^Ly6D^+^), were analyzed by flow cytometry (pre-gate: Lin^−^CD127^+^CD115^−^ CD117^int/lo^CD135^+^) before culture. (B–C) Purified ALPs, BLPs, and pre-pDCs were stimulated with FL or FL+R848 for 2 days, then cultured in FL-only medium for an additional 4 days. Representative plots showing pDCs and cDCs (pre-gate: CD11c^int/+^), and cDC subsets (pre-gate: CD11c^int/+^B220^−^CD11b^+^) derived from each progenitor on day 6 (B). Numbers for each population are shown (C, *n* = 4–9). Each symbol represents an individual experiment; bars indicate mean ± SD. Statistical significance was determined by two-tailed unpaired Student’s *t*-tests. *, *p* < 0.05; **, *p* < 0.01; ***, *p* < 0.001; ****, *p* < 0.0001; ns, not significant.

**Fig. S5.**
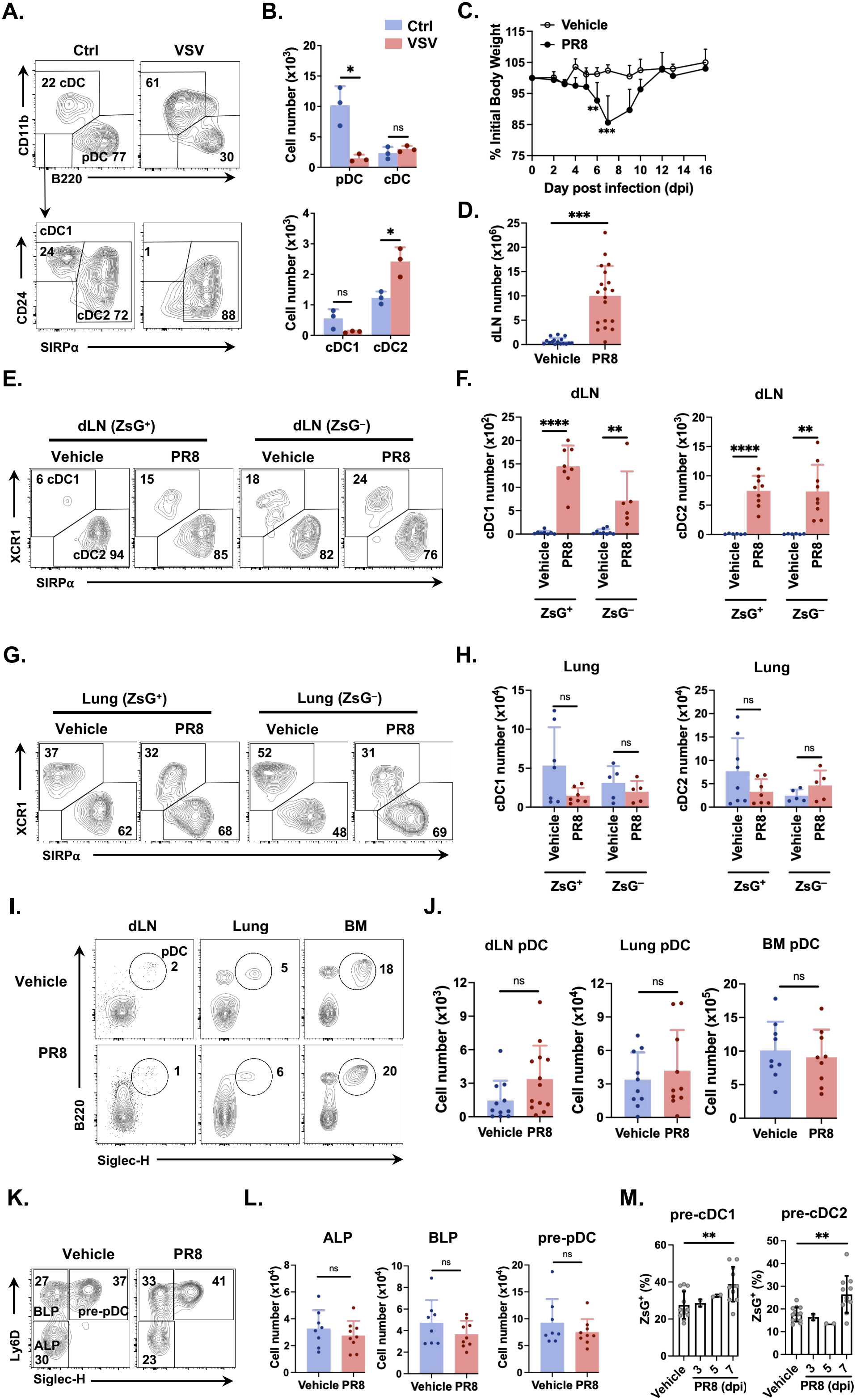
Viral infection shifts CLP output toward cDC2 in vitro and alters DC precursors in *vivo*. (A–B) CLPs were exposed to heat-inactivated VSV at an MOI of 100 for 2 days, then cultured in FL-only medium for an additional 4 days. Representative plots showing CLP-derived pDCs and cDCs (pre-gate: CD11c^int/+^), and cDC subsets (pre-gate: CD11c^int/+^B220^−^CD11b^+^) on day 6 (A). Numbers for each population are shown (B, *n* = 3). (C–D) WT mice were i.n. infected with PR8 or left uninfected (vehicle). Body weight was monitored after infection (C, *n* = 2–8), and total dLN cellularity was measured at 7 dpi (D, *n* = 16–19). (E–H) *Il7r*^cre^*R26*^ZsG^ mice were infected as in (C). dLNs and lungs were harvested and analyzed by flow cytometry. Representative plots showing cDC1s and cDC2s in ZsG^+^ and ZsG^−^ compartments of dLN (E) and lung (G) (pre-gate: Lin^−^CD45.2^+^CD64^−^CD11c^+^MHC-II^+^ZsG^+^). Numbers of ZsG^+^ and ZsG^−^ cDC1s and cDC2s in the dLN (F, *n* = 6–9) and lung (H, *n* = 5–8) are shown. (I–J) Same as in (E), except pDCs were analyzed in the dLNs, lung, and BM. Representative plots showing pDCs in indicated tissues (pre-gate: CD45.2^+^Lin^−^ CD64^−^) (I). Numbers of pDCs are shown (J, *n* = 10–11). (K–L) *Il7r*^cre^*R26*^ZsG^ mice were i.n. infected with PR8 or left uninfected (vehicle). Lymphoid progenitor subsets in the BM were analyzed at 7 dpi. Representative plots showing ALPs (Siglec-H^−^Ly6D^−^), BLPs (Siglec-H^−^Ly6D^+^), and pre-pDCs (Siglec-H^+^Ly6D^+^) (pre-gate: Lin^−^CD127^+^CD115^−^ CD117^int/lo^CD135^+^) (K). Numbers of each progenitor are shown (L, *n* = 8–9). (M) Same as in (I), except that the ZsG^+^ labeling frequency of BM pre-cDC1s and pre-cDC2s was analyzed at 3, 5, and 7 dpi (*n* = 2–13). Each symbol represents an individual experiment (B) or one mouse (C–M); bars indicate mean ± SD. Vehicle and PR8 groups were compared by two-tailed unpaired Student’s *t*-tests. Comparisons involving groups with *n* = 2 are shown without statistical testing. *, *p* < 0.05; **, *p* < 0.01; ***, *p* < 0.001; ****, *p* < 0.0001; ns, not significant.

**Fig. S6.**
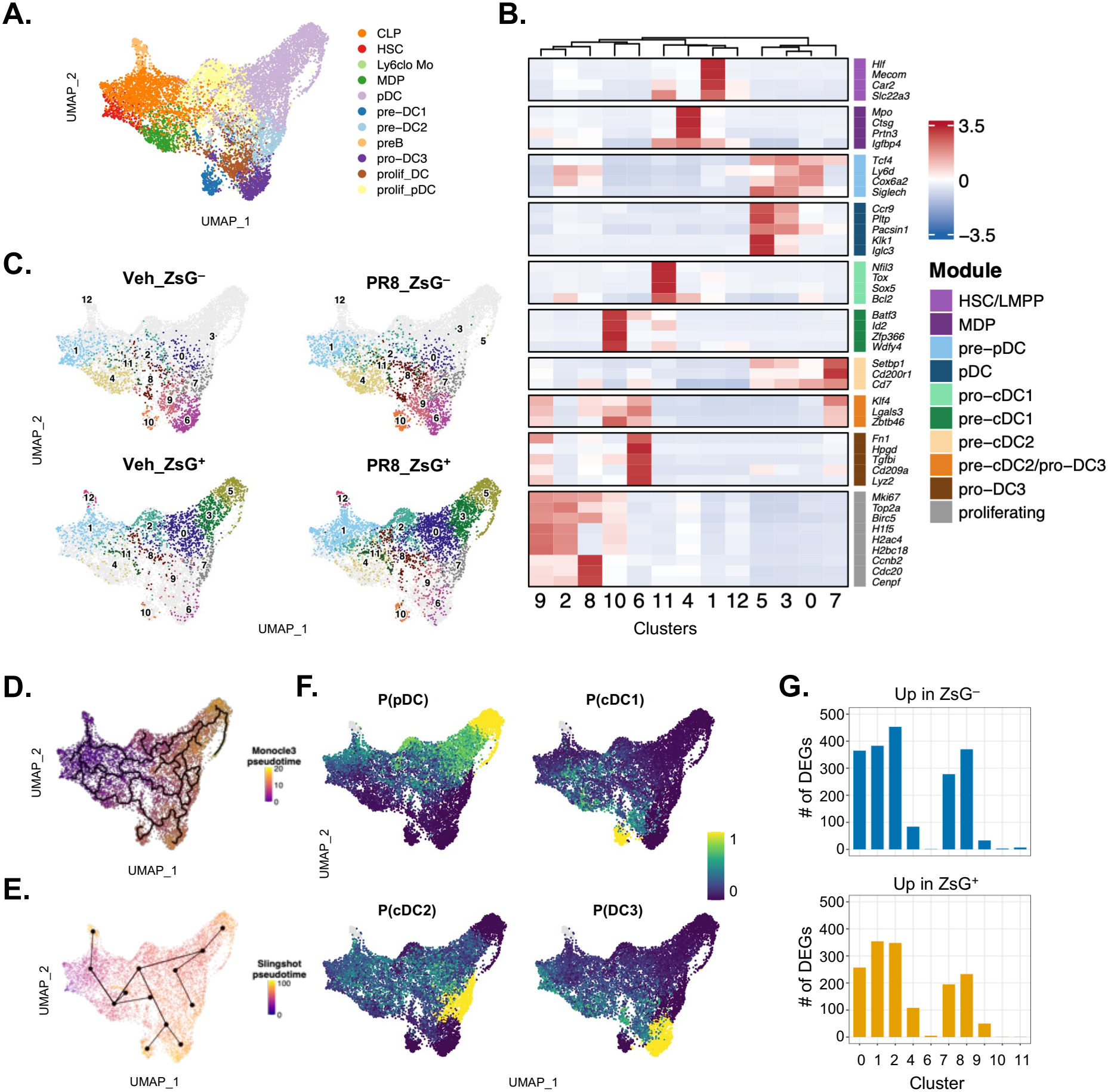
Annotation, composition, and trajectory analysis of BM DC progenitors after influenza infection. (A) UMAP annotated by reference mapping to a published BM progenitor dataset (Liu, 2023). (B) Heatmap of z-scored average log-normalized expression of lineage-defining genes across clusters; genes were ordered by hierarchical clustering. Color-coded modules indicate TFs and markers of progenitors, precursors, and proliferating cells. (C) UMAP in Fig. 6B, split by sample. (D–E) Trajectory inference by Monocle3, with the learned principal graph in black (D), and by Slingshot, with cluster centroids and inferred lineage connections in black (E). (F) Per-cell fate bias toward the pDC, cDC1, cDC2, and DC3 lineages, predicted by FateID. P indicates the probability of commitment to the indicated lineage (color scale 0–1). Cluster 12 was excluded from the analysis. (G) Number of DEGs upregulated in ZsG^−^ (blue) versus ZsG^+^ (orange) cells within each cluster. Clusters 3, 5, and 12 were excluded due to insufficient cell representation in one origin.

**Fig. S7.**
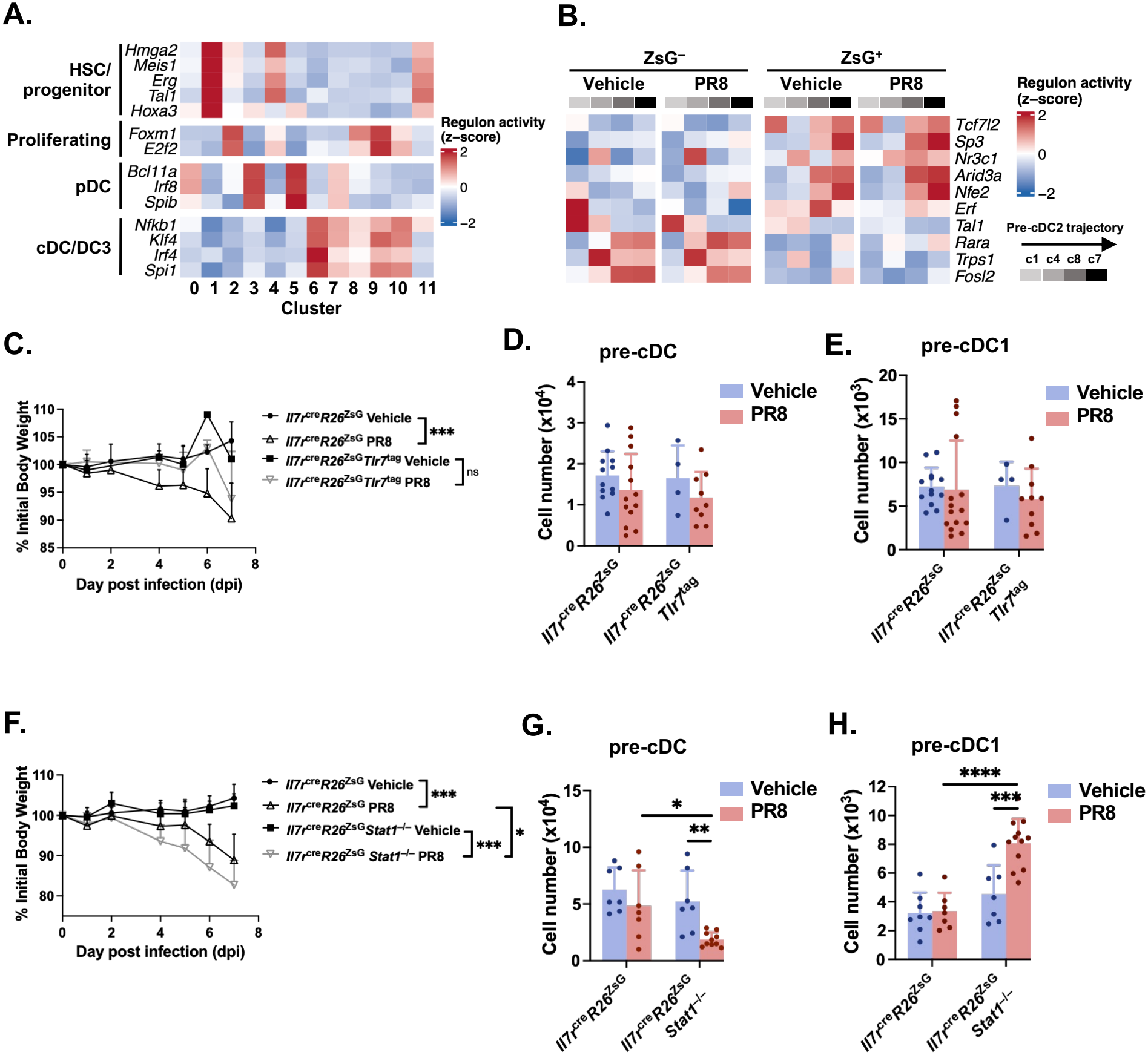
SCENIC validation and effects of influenza infection in the absence of TLR7 and STAT1. (A) Heatmap of z-scored SCENIC regulon activity (AUC) across clusters 0–11, with rows grouped by association with hematopoietic progenitors, proliferation, and pDC and cDC/DC3 subsets. (B) Regulons that differ between ZsG^+^ and ZsG^−^ cells along the pre-cDC2 trajectory. (C–H) *Il7r^cre^R26^ZsG^* and *Il7r^cre^R26^ZsG^Tlr7^tag^* mice (C–E) or *Il7r^cre^R26^ZsG^Stat1^−/−^*mice (F–H) were infected i.n. with PR8 or left uninfected (vehicle). Body weight was monitored after infection (C, *n* = 5–13; F, *n* = 5–13). Numbers of ZsG^+^ BM pre-cDCs (D, *n* = 4–13; G, *n* = 7–10) and BM pre-cDC1s (E, *n* = 4–15; H, *n* = 7–12) at 7 dpi are shown. Each symbol represents one mouse; bars indicate mean ± SD. Body weight curves were compared at each time point by a two-tailed unpaired *t*-test (C and F); precursor numbers were compared by two-tailed unpaired Student’s *t*-tests. *, *p* < 0.05; **, *p* < 0.01; ***, *p* < 0.001; ****, *p* < 0.0001; ns, not significant.

**Supplementary Table 1.** Antibodies used for cell sorting and flow cytometry.

**Supplementary Table 2.** Primer sequences used in this study.

**Supplementary Table 3.** Differentially expressed genes of each cluster in the scRNA-seq dataset.

**Supplementary Table 4.** Cell number and proportion of each cluster in each sample of the scRNA-seq dataset.

**Supplementary Table 5.** Differentially expressed genes between ZsG^+^ and ZsG^−^ cells within each cluster.

## References

Aibar, S., C.B. González-Blas, T. Moerman, V.A. Huynh-Thu, H. Imrichova, G. Hulselmans, F. Rambow, J.-C. Marine, P. Geurts, J. Aerts, J. Van Den Oord, Z.K. Atak, J. Wouters, and S. Aerts. 2017. SCENIC: single-cell regulatory network inference and clustering. Nat. Methods. 14:1083–1086. doi:10.1038/nmeth.4463.

Anderson, D.A., C.-A. Dutertre, F. Ginhoux, and K.M. Murphy. 2021. Genetic models of human and mouse dendritic cell development and function. Nat. Rev. Immunol. 21:101–115. doi:10.1038/s41577-020-00413-x.

Arroyo Hornero, R., R.A. Maqueda-Alfaro, M.A. Solís-Barbosa, R.A. Leylek, O. Medina Chavez, O.M. Martinez, A. Gottfried-Blackmore, and J. Idoyaga. 2025. TNF and type I interferon crosstalk controls the fate and function of plasmacytoid dendritic cells. Nat. Immunol. 26:1540–1552. doi:10.1038/s41590-025-02234-3.

Belz, G.T., and S.L. Nutt. 2012. Transcriptional programming of the dendritic cell network. Nat. Rev. Immunol. 12:101–113. doi:10.1038/nri3149.

Buechler, M.B., H.M. Akilesh, and J.A. Hamerman. 2016. Cutting Edge: Direct Sensing of TLR7 Ligands and Type I IFN by the Common Myeloid Progenitor Promotes mTOR/PI3K-Dependent Emergency Myelopoiesis. J. Immunol. 197:2577–2582. doi:10.4049/jimmunol.1600813.

Cabeza-Cabrerizo, M., C.M. Minutti, M.P. da Costa, A. Cardoso, R.P. Jenkins, J. Kulikauskaite, M.D. Buck, C. Piot, N. Rogers, S. Crotta, L. Whittaker, H.H. Encabo, J.W. McCauley, J.E. Allen, M. Pasparakis, A. Wack, E. Sahai, and C. Reis e Sousa. 2021. Recruitment of dendritic cell progenitors to foci of influenza A virus infection sustains immunity. Sci. Immunol. 6:eabi9331. doi:10.1126/sciimmunol.abi9331.

Cabeza-Cabrerizo, M., J. Van Blijswijk, S. Wienert, D. Heim, R.P. Jenkins, P. Chakravarty, N. Rogers, B. Frederico, S. Acton, E. Beerling, J. Van Rheenen, H. Clevers, B.U. Schraml, M. Bajénoff, M. Gerner, R.N. Germain, E. Sahai, F. Klauschen, and C. Reis E Sousa. 2019. Tissue clonality of dendritic cell subsets and emergency DCpoiesis revealed by multicolor fate mapping of DC progenitors. Sci. Immunol. 4:eaaw1941. doi:10.1126/sciimmunol.aaw1941.

Carotta, S., A. Dakic, A. D’Amico, S.H.M. Pang, K.T. Greig, S.L. Nutt, and L. Wu. 2010. The Transcription Factor PU.1 Controls Dendritic Cell Development and Flt3 Cytokine Receptor Expression in a Dose-Dependent Manner. Immunity. 32:628–641. doi:10.1016/j.immuni.2010.05.005.

Chen, C.Y. 2021. Transcriptomic Analysis and C-Terminal Epitope Tagging Reveal Differential Processing and Signaling of Endogenous TLR3 and TLR7. Front Immunol. 12:686060. doi:10.3389/fimmu.2021.686060.

Chen, Y.L. 2013. A type I IFN-Flt3 ligand axis augments plasmacytoid dendritic cell development from common lymphoid progenitors. J Exp Med. 210:2515–2522. doi:10.1084/jem.20130536.

Chen, Y.-L., S. Chang, T.-T. Chen, and C.-K. Lee. 2015. Efficient Generation of Plasmacytoid Dendritic Cell from Common Lymphoid Progenitors by Flt3 Ligand. PLOS ONE. 10:e0135217. doi:10.1371/journal.pone.0135217.

Chopin, M. 2016. RUNX2 Mediates Plasmacytoid Dendritic Cell Egress from the Bone Marrow and Controls Viral Immunity. Cell Rep. 15:866–878. doi:10.1016/j.celrep.2016.03.066.

Chopin, M. 2019. Transcription Factor PU.1 Promotes Conventional Dendritic Cell Identity and Function via Induction of Transcriptional Regulator DC-SCRIPT. Immunity. 50:77-90.e75. doi:10.1016/j.immuni.2018.11.010.

Cisse, B. 2008. Transcription Factor E2-2 Is an Essential and Specific Regulator of Plasmacytoid Dendritic Cell Development. Cell. 135:37–48. doi:10.1016/j.cell.2008.09.016.

Dress, R.J. 2019. Plasmacytoid dendritic cells develop from Ly6D(+) lymphoid progenitors distinct from the myeloid lineage. Nat Immunol. 20:852–864. doi:10.1038/s41590-019-0420-3.

Durbin, J.E., R. Hackenmiller, M.C. Simon, and D.E. Levy. 1996. Targeted disruption of the mouse Stat1 gene results in compromised innate immunity to viral disease. Cell. 84:443–450. doi:10.1016/S0092-8674(00)81289-1.

Dutertre, C.-A., E. Becht, S.E. Irac, A. Khalilnezhad, V. Narang, S. Khalilnezhad, P.Y. Ng, L.L. Van Den Hoogen, J.Y. Leong, B. Lee, M. Chevrier, X.M. Zhang, P.J.A. Yong, G. Koh, J. Lum, S.W. Howland, E. Mok, J. Chen, A. Larbi, H.K.K. Tan, T.K.H. Lim, P. Karagianni, A.G. Tzioufas, B. Malleret, J. Brody, S. Albani, J. Van Roon, T. Radstake, E.W. Newell, and F. Ginhoux. 2019. Single-Cell Analysis of Human Mononuclear Phagocytes Reveals Subset-Defining Markers and Identifies Circulating Inflammatory Dendritic Cells. Immunity. 51:573–589.e8. doi:10.1016/j.immuni.2019.08.008.

Eriksson, M., S. Nylén, and K.-O. Grönvik. 2022. T cell kinetics reveal expansion of distinct lung T cell subsets in acute versus in resolved influenza virus infection. Front. Immunol. 13. doi:10.3389/fimmu.2022.949299.

Fogg, D.K., C. Sibon, C. Miled, S. Jung, P. Aucouturier, D.R. Littman, A. Cumano, and F. Geissmann. 2006. A Clonogenic Bone Marrow Progenitor Specific for Macrophages and Dendritic Cells. Science. 311:83–87. doi:10.1126/science.1117729.

Grajales-Reyes, G.E. 2015. Batf3 maintains autoactivation of Irf8 for commitment of a CD8α+ conventional DC clonogenic progenitor. Nat. Immunol. 16:708–717. doi:10.1038/ni.3197.

Guilliams, M., F. Ginhoux, C. Jakubzick, S.H. Naik, N. Onai, B.U. Schraml, E. Segura, R. Tussiwand, and S. Yona. 2014. Dendritic cells, monocytes and macrophages: a unified nomenclature based on ontogeny. Nat. Rev. Immunol. 14:571–578. doi:10.1038/nri3712.

Helft, J., F. Anjos-Afonso, A.G. Van Der Veen, P. Chakravarty, D. Bonnet, and C. Reis E Sousa. 2017. Dendritic Cell Lineage Potential in Human Early Hematopoietic Progenitors. Cell Rep. 20:529–537. doi:10.1016/j.celrep.2017.06.075.

Herman, J.S., Sagar, and D. Grün. 2018. FateID infers cell fate bias in multipotent progenitors from single-cell RNA-seq data. Nat. Methods. 15:379–386. doi:10.1038/nmeth.4662.

Hermesh, T., B. Moltedo, T.M. Moran, and C.B. López. 2010. Antiviral Instruction of Bone Marrow Leukocytes during Respiratory Viral Infections. Cell Host Microbe. 7:343–353. doi:10.1016/j.chom.2010.04.006.

Huang, X., S. Dorta-Estremera, Y. Yao, N. Shen, and W. Cao. 2015. Predominant Role of Plasmacytoid Dendritic Cells in Stimulating Systemic Autoimmunity. Front Immunol. 6:526. doi:10.3389/fimmu.2015.00526.

Inlay, M.A. 2009. Ly6d marks the earliest stage of B-cell specification and identifies the branchpoint between B-cell and T-cell development. Genes Dev. 23:2376–2381. doi:10.1101/gad.1836009.

Iwasaki, A., and P.S. Pillai. 2014. Innate immunity to influenza virus infection. Nat Rev Immunol. 14:315–328. doi:10.1038/nri3665.

Jo, Y., T.T. Greene, C. Chiale, K. Zhang, Z. Fang, S. Dallari, N. Marooki, W. Wang, and E.I. Zuniga. 2025. Genomic analysis of progenitors in viral infection implicates glucocorticoids as suppressors of plasmacytoid dendritic cell generation. Proc. Natl. Acad. Sci. 122:e2410092122. doi:10.1073/pnas.2410092122.

Kanayama, M., Y. Izumi, T. Akashi, Y. Hiraoka, and T. Ohteki. 2025. Diverse developmental pathways of lymphoid conventional dendritic cells with distinct tissue distribution and function. Sci. Adv. 11:eadt4909. doi:10.1126/sciadv.adt4909.

Karsunky, H., M. Merad, A. Cozzio, I.L. Weissman, and M.G. Manz. 2003. Flt3 ligand regulates dendritic cell development from Flt3+ lymphoid and myeloid-committed progenitors to Flt3+ dendritic cells in vivo. J Exp Med. 198:305–313. doi:10.1084/jem.20030323.

Khan, N., K.A. Tran, R. Chevre, V. Locher, M. Richter, S. Sun, M. Sadeghi, E. Pernet, A. Herrero-Cervera, A. Grant, A. Saif, J. Downey, E. Kaufmann, S.A. Khader, P. Joubert, L.B. Barreiro, B.G. Yipp, O. Soehnlein, and M. Divangahi. 2025. β-Glucan reprograms neutrophils to promote disease tolerance against influenza A virus. Nat. Immunol. 26:174–187. doi:10.1038/s41590-024-02041-2.

Lama, C., D. Isakov, S. Rosenberg, M. Quijada-Álamo, M.S. Saurty-Seerunghen, S. Moein, M. Nozais, T.-A. Abera, O. Sakaguchi, M. Totwani, G. Freed, L. Zaydon, C.-L. Poon, N. Parghi, A. Kubas-Meyer, A.X. Xie, M. Omar, D. Choi, F. Castillo-Tokumori, G. Abu-Zeinah, A. Dillard, S. Ganesan, N.D. Omans, N. Dusaj, P. Chamely, E. Mimitou, P. Smibert, H.E. Kosiorek, A.C. Dueck, R. Weinberg, R. Chaligne, B. Marcellino, L. Marchionni, S. Patel, P. Simonson, D.A. Landau, E. Wagenblast, R. Hoffman, and A.S. Nam. 2026. Type 1 interferon perturbates clonal competition by reshaping human blood development. Nat. Genet. 58:2880–2894. doi:10.1038/s41588-026-02751-3.

Lee, B. 2017. STAT1 Is Required for Suppression of Type 17 Immunity during Influenza and Bacterial Superinfection. ImmunoHorizons. 1:81–91. doi:10.4049/immunohorizons.1700030.

Leylek, R. 2019. Integrated Cross-Species Analysis Identifies a Conserved Transitional Dendritic Cell Population. Cell Rep. 29:3736–3750.e3738. doi:10.1016/j.celrep.2019.11.042.

Li, H.S., A. Gelbard, G.J. Martinez, E. Esashi, H. Zhang, H. Nguyen-Jackson, Y.-J. Liu, W.W. Overwijk, and S.S. Watowich. 2011. Cell-intrinsic role for IFN-α–STAT1 signals in regulating murine Peyer patch plasmacytoid dendritic cells and conditioning an inflammatory response. Blood. 118:3879–3889. doi:10.1182/blood-2011-04-349761.

Lin, S.-J., K.-M. Lin, S.-Y.J. Chen, C.-C. Ku, C.-W. Huang, C.-H. Huang, M. Gale, and C.-H. Tsai. 2023. Type I Interferon Orchestrates Demand-Adapted Monopoiesis during Influenza A Virus Infection via STAT1-Mediated Upregulation of Macrophage Colony-Stimulating Factor Receptor Expression. J. Virol. 97:e00102–23. doi:10.1128/jvi.00102-23.

Liou, L., A.L. Blasius, M.J. Welch, M. Colonna, M.B.A. Oldstone, and E.I. Zuniga. 2008. *In vivo* conversion of BM plasmacytoid DC into CD11b^+^ conventional DC during virus infection. Eur. J. Immunol. 38:3388–3394. doi:10.1002/eji.200838282.

Liu, Z. 2023. Dendritic cell type 3 arises from Ly6C+ monocyte-dendritic cell progenitors. Immunity. 56:1761–1777.e1766. doi:10.1016/j.immuni.2023.07.001.

Macal, M. 2018. Self-Renewal and Toll-like Receptor Signaling Sustain Exhausted Plasmacytoid Dendritic Cells during Chronic Viral Infection. Immunity. 48:730–744.e735. doi:10.1016/j.immuni.2018.03.020.

Madisen, L., T.A. Zwingman, S.M. Sunkin, S.W. Oh, H.A. Zariwala, H. Gu, L.L. Ng, R.D. Palmiter, M.J. Hawrylycz, A.R. Jones, E.S. Lein, and H. Zeng. 2010. A robust and high-throughput Cre reporting and characterization system for the whole mouse brain. Nat. Neurosci. 13:133–140. doi:10.1038/nn.2467.

McKenna, H.J., K.L. Stocking, R.E. Miller, K. Brasel, T. De Smedt, E. Maraskovsky, C.R. Maliszewski, D.H. Lynch, J. Smith, B. Pulendran, E.R. Roux, M. Teepe, S.D. Lyman, and J.J. Peschon. 2000. Mice lacking flt3 ligand have deficient hematopoiesis affecting hematopoietic progenitor cells, dendritic cells, and natural killer cells. Blood. 95:3489–3497. doi:10.1182/blood.V95.11.3489.

Momenilandi, M., R. Lévy, S. Sobrino, J. Li, C. Lagresle-Peyrou, H. Esmaeilzadeh, A. Fayand, C. Le Floc’h, A. Guérin, E. Della Mina, D. Shearer, O.M. Delmonte, A. Yatim, K. Mulder, M. Mancini, D. Rinchai, A. Denis, A.-L. Neehus, K. Balogh, S. Brendle, H. Rokni-Zadeh, M. Changi-Ashtiani, Y. Seeleuthner, C. Deswarte, B. Bessot, C. Cremades, M. Materna, A. Cederholm, M. Ogishi, Q. Philippot, O. Beganovic, M. Ackermann, M. Wuyts, T. Khan, S. Fouéré, F. Herms, J. Chanal, B. Palterer, J. Bruneau, T.J. Molina, S. Leclerc-Mercier, J.-L. Prétet, L. Youssefian, H. Vahidnezhad, N. Parvaneh, K.G. Claeys, R. Schrijvers, M. Luka, P. Pérot, J. Fourgeaud, C. Nourrisson, P. Poirier, E. Jouanguy, S. Boisson-Dupuis, J. Bustamante, L.D. Notarangelo, N. Christensen, N. Landegren, L. Abel, N. Marr, E. Six, D. Langlais, T. Waterboer, F. Ginhoux, C.S. Ma, S.G. Tangye, I. Meyts, N. Lachmann, J. Hu, M. Shahrooei, X. Bossuyt, J.-L. Casanova, and V. Béziat. 2024. FLT3L governs the development of partially overlapping hematopoietic lineages in humans and mice. Cell. 187:2817–2837.e31. doi:10.1016/j.cell.2024.04.009.

Nagai, Y., K.P. Garrett, S. Ohta, U. Bahrun, T. Kouro, S. Akira, K. Takatsu, and P.W. Kincade. 2006. Toll-like Receptors on Hematopoietic Progenitor Cells Stimulate Innate Immune System Replenishment. Immunity. 24:801–812. doi:10.1016/j.immuni.2006.04.008.

Naik, S.H., P. Sathe, H.-Y. Park, D. Metcalf, A.I. Proietto, A. Dakic, S. Carotta, M. O’Keeffe, M. Bahlo, A. Papenfuss, J.-Y. Kwak, L. Wu, and K. Shortman. 2007. Development of plasmacytoid and conventional dendritic cell subtypes from single precursor cells derived in vitro and in vivo. Nat. Immunol. 8:1217–1226. doi:10.1038/ni1522.

Nutt, S.L., and M. Chopin. 2020. Transcriptional Networks Driving Dendritic Cell Differentiation and Function. Immunity. 52:942–956. doi:10.1016/j.immuni.2020.05.005.

Onai, N., A. Obata-Onai, M.A. Schmid, T. Ohteki, D. Jarrossay, and M.G. Manz. 2007. Identification of clonogenic common Flt3+M-CSFR+ plasmacytoid and conventional dendritic cell progenitors in mouse bone marrow. Nat. Immunol. 8:1207–1216. doi:10.1038/ni1518.

Onai, N., A. Obata-Onai, R. Tussiwand, A. Lanzavecchia, and M.G. Manz. 2006. Activation of the Flt3 signal transduction cascade rescues and enhances type I interferon–producing and dendritic cell development. J. Exp. Med. 203:227–238. doi:10.1084/jem.20051645.

Pereira Da Costa, M., C.M. Minutti, C. Piot, E. Giampazolias, A. Cardoso, M. Cabeza-Cabrerizo, N.C. Rogers, M. Lebrusant-Fernandez, C.S. Iliakis, A. Wack, and C. Reis E Sousa. 2023. Interplay between CXCR4 and CCR2 regulates bone marrow exit of dendritic cell progenitors. Cell Rep. 42:112881. doi:10.1016/j.celrep.2023.112881.

Persson, E.K., H. Uronen-Hansson, M. Semmrich, A. Rivollier, K. Hägerbrand, J. Marsal, S. Gudjonsson, U. Håkansson, B. Reizis, K. Kotarsky, and W.W. Agace. 2013. IRF4 Transcription-Factor-Dependent CD103+CD11b+ Dendritic Cells Drive Mucosal T Helper 17 Cell Differentiation. Immunity. 38:958–969. doi:10.1016/j.immuni.2013.03.009.

Pucella, J.N., R.A. Maqueda-Alfaro, H. Ni, F. Bandeira Sulczewski, A. Eichinger, E. Esteva, A.C. Ra, A. Das, O.A. Perez, J. Feng, M. Stoeckius, P. Smibert, A. Khodadadi-Jamayran, I. Dolgalev, E. Ivanova, S. Sota, K. Cadwell, S.B. Koralov, J. Zhong, C. Soni, D.B. Stetson, S.P. Weisberg, D.L. Farber, J. Idoyaga, and B. Reizis. 2025. Tonic type I interferon signaling optimizes the antiviral function of plasmacytoid dendritic cells. Nat. Immunol. 26:1946– 1961. doi:10.1038/s41590-025-02279-4.

Reizis, B. 2019. Plasmacytoid Dendritic Cells: Development, Regulation, and Function. Immunity. 50:37–50. doi:10.1016/j.immuni.2018.12.027.

Rodrigues, P.F. 2018. Distinct progenitor lineages contribute to the heterogeneity of plasmacytoid dendritic cells. Nat. Immunol. 19:711–722. doi:10.1038/s41590-018-0136-9.

Rodrigues, P.F. 2023. pDC-like cells are pre-DC2 and require KLF4 to control homeostatic CD4 T cells. Sci Immunol. 8:eadd4132. doi:10.1126/sciimmunol.add4132.

Rodrigues, P.F. 2024. Progenitors of distinct lineages shape the diversity of mature type 2 conventional dendritic cells. Immunity. 57:1567–1585.e1565. doi:10.1016/j.immuni.2024.05.007.

Sathe, P., D. Vremec, L. Wu, L. Corcoran, and K. Shortman. 2013. Convergent differentiation: myeloid and lymphoid pathways to murine plasmacytoid dendritic cells. Blood. 121:11–19. doi:10.1182/blood-2012-02-413336.

Satpathy, A.T. 2013. Notch2-dependent classical dendritic cells orchestrate intestinal immunity to attaching-and-effacing bacterial pathogens. Nat Immunol. 14:937–948. doi:10.1038/ni.2679.

Sawai, C.M. 2013. Transcription factor Runx2 controls the development and migration of plasmacytoid dendritic cells. J. Exp. Med. 210:2151–2159. doi:10.1084/jem.20130443.

Schlenner, S.M. 2010. Fate Mapping Reveals Separate Origins of T Cells and Myeloid Lineages in the Thymus. Immunity. 32:426–436. doi:10.1016/j.immuni.2010.03.005.

Schlitzer, A. 2015. Identification of cDC1-and cDC2-committed DC progenitors reveals early lineage priming at the common DC progenitor stage in the bone marrow. Nat Immunol. 16:718–728. doi:10.1038/ni.3200.

Schmit, T. 2022. Interferon-γ promotes monocyte-mediated lung injury during influenza infection. Cell Rep. 38:110456. doi:10.1016/j.celrep.2022.110456.

Sulczewski, F.B., R.A. Maqueda-Alfaro, M. Alcántara-Hernández, O.A. Perez, S. Saravanan, T.J. Yun, D. Seong, R. Arroyo Hornero, H.M. Raquer-McKay, E. Esteva, Z.R. Lanzar, R.A. Leylek, N.M. Adams, A. Das, A.H. Rahman, A. Gottfried-Blackmore, B. Reizis, and J. Idoyaga. 2023. Transitional dendritic cells are distinct from conventional DC2 precursors and mediate proinflammatory antiviral responses. Nat. Immunol. 24:1265–1280. doi:10.1038/s41590-023-01545-7.

Swiecki, M. 2011. Type I interferon negatively controls plasmacytoid dendritic cell numbers in vivo. J. Exp. Med. 208:2367–2374. doi:10.1084/jem.20110654.

Swiecki, M., and M. Colonna. 2015. The multifaceted biology of plasmacytoid dendritic cells. Nat. Rev. Immunol. 15:471–485. doi:10.1038/nri3865.

Takizawa, H., S. Boettcher, and M.G. Manz. 2012. Demand-adapted regulation of early hematopoiesis in infection and inflammation. Blood. 119:2991–3002. doi:10.1182/blood-2011-12-380113.

Takizawa, H., K. Fritsch, L.V. Kovtonyuk, Y. Saito, C. Yakkala, K. Jacobs, A.K. Ahuja, M. Lopes, A. Hausmann, W.-D. Hardt, Á. Gomariz, C. Nombela-Arrieta, and M.G. Manz. 2017. Pathogen-Induced TLR4-TRIF Innate Immune Signaling in Hematopoietic Stem Cells Promotes Proliferation but Reduces Competitive Fitness. Cell Stem Cell. 21:225-240.e5. doi:10.1016/j.stem.2017.06.013.

Tsai, M.-H., and C.-K. Lee. 2018. STAT3 Cooperates With Phospholipid Scramblase 2 to Suppress Type I Interferon Response. Front. Immunol. 9:1886. doi:10.3389/fimmu.2018.01886.

Tussiwand, R. 2015. Klf4 expression in conventional dendritic cells is required for T helper 2 cell responses. Immunity. 42:916–928. doi:10.1016/j.immuni.2015.04.017.

Waskow, C., K. Liu, G. Darrasse-Jèze, P. Guermonprez, F. Ginhoux, M. Merad, T. Shengelia, K. Yao, and M. Nussenzweig. 2008. The receptor tyrosine kinase Flt3 is required for dendritic cell development in peripheral lymphoid tissues. Nat. Immunol. 9:676–683. doi:10.1038/ni.1615.

Welner, R.S. 2008. Lymphoid precursors are directed to produce dendritic cells as a result of TLR9 ligation during herpes infection. Blood. 112:3753–3761. doi:10.1182/blood-2008-04-151506.

Wu, L., A. D’Amico, H. Hochrein, M. O’Keeffe, K. Shortman, and K. Lucas. 2001. Development of thymic and splenic dendritic cell populations from different hemopoietic precursors. Blood. 98:3376–3382. doi:10.1182/blood.V98.12.3376.

Zhan, Y., K.V. Chow, P. Soo, Z. Xu, J.L. Brady, K.E. Lawlor, S.L. Masters, M. O’keeffe, K. Shortman, J.-G. Zhang, and A.M. Lew. 2016. Plasmacytoid dendritic cells are short-lived: reappraising the influence of migration, genetic factors and activation on estimation of lifespan. Sci. Rep. 6:25060. doi:10.1038/srep25060.

Zhang, S., C. Audiger, M. Chopin, and S.L. Nutt. 2023. Transcriptional regulation of dendritic cell development and function. Front Immunol. 14:1182553. doi:10.3389/fimmu.2023.1182553.

Zhu, Y., P. Cai, Z. Li, S. Zhang, W.T. Kong, H. Wang, F. Gao, Y. Zeng, J. Qian, B. Su, Z. Liu, and F. Ginhoux. 2025. Transcription factors TCF4 and KLF4 respectively control the development of the DC2A and DC2B lineages. Nat. Immunol. 26:1275–1286. doi:10.1038/s41590-025-02208-5.

Zuniga, E.I., D.B. McGavern, J.L. Pruneda-Paz, C. Teng, and M.B.A. Oldstone. 2004. Bone marrow plasmacytoid dendritic cells can differentiate into myeloid dendritic cells upon virus infection. Nat. Immunol. 5:1227–1234. doi:10.1038/ni1136.

